# Scavenger Receptor A Functions as a Major Driver of Breast Cancer Metastasis by Orchestrating Macrophage−Tumor Cell Interplay and Remodeling the Lung Metastatic Niche

**DOI:** 10.64898/2026.12.11.773302

**Authors:** Zheng Liu, Jinyang Cai, Chunqing Guo, Hallie Blevins, Wei Wang, Thuy-An Nyugen, Daming Zuo, Hongxia Wang, Priscilla Hwang, Mikhail Dozmorov, Yan Zhang, Chunhao Li, Xiangjun Fang, Swash Das, Harry D. Bear, Syed Shah, Paul B. Fisher, Xiang-Yang Wang

**Author notes:** **Equal contributions:** Z.L., J.C.

## Abstract

Cancer metastasis is a leading cause of cancer-related mortality. Although macrophages (MΦ) are well recognized for their roles in tumor dissemination and colonization, the molecular determinants that shape their phenotypes and functions during metastasis remain incompletely understood. We now identify scavenger receptor A (SRA/CD204), an immune pattern recognition receptor highly expressed by MΦ, as a key regulator of tumor–MΦ crosstalk that promotes breast cancer (BCa) lung metastasis. SRA expression is markedly elevated in lung-associated MΦ in both mice and patients with BCa lung metastases. Using experimental and spontaneous BCa lung metastasis models, we demonstrate that SRA loss profoundly impairs MΦ-dependent metastatic outgrowth in the lungs. SRA deletion transforms the metastatic lung microenvironment by attenuating epithelial–mesenchymal transition (EMT)-associated signatures while promoting an immunostimulatory state. Mechanistic studies reveal that SRA-expressing MΦ promote EMT-associated features and the invasive capacity of BCa cells through CXCL1 production. In contrast, MΦ associated with lung metastases in SRA-deficient mice, as well as SRA-lacking MΦ following interaction with BCa cells, acquire a classically activated, M1-like phenotype with enhanced tumoricidal activity, highlighting the critical role of SRA in guiding tumor-promoting MΦ polarization. Furthermore, SRA loss enhances MΦ-mediated natural killer (NK) cell activation, contributing to the inhibition of lung metastasis. Pharmacological inhibition or antibody blockade of SRA attenuates BCa cell invasiveness and reduces metastatic burden. Our findings establish SRA as a novel host factor that orchestrates macrophage-tumor crosstalk as well as macrophage-mediated NK cell activation, thereby remodeling the lung metastatic niche to support BCa metastasis.

**Statement of Significance:** This study identifies scavenger receptor A as a key host factor that orchestrates dynamic macrophage-tumor crosstalk and remodels the lung metastatic niche to promote breast cancer colonization.

## 1. Introduction

Metastasis, defined as the spread of cancer cells from a primary tumor to distant organs, is the leading cause of cancer-related mortality, including in breast cancer (BCa) (1,2). Although intrinsic oncogenic alterations drive cancer cell invasion, accumulating evidence indicates that complex, multilayered interactions between tumor cells and nonmalignant host cells reshape the tumor microenvironment and metastatic niche to facilitate cancer progression and metastasis, including in BCa (3,4). Indeed, dynamic interactions between cancer cells and host cells, such as immune cells and fibroblasts, can induce the migratory and invasive properties of cancer cells, thereby facilitating their successful colonization of distant organs. Identifying and understanding the host factors that drive these pro-metastatic interactions will not only provide important insights into the mechanisms underlying metastasis but may also reveal novel therapeutic opportunities (5).

Both clinical and preclinical studies have established the critical role of macrophages in cancer cell dissemination and metastasis (4,6). Macrophages (MΦ) exhibit remarkable phenotypic and functional plasticity and can differentiate into distinct activation states in response to changes in their microenvironment (7). Classically activated M1-like macrophages exert immunostimulatory and tumoricidal effects, typically characterized by increased expression of inducible nitric oxide synthase (iNOS), major histocompatibility complex class II (MHC-II), and interleukin (IL)-12. In contrast, alternatively activated M2-like macrophages, characterized by elevated expression of arginase-1, mannose receptor CD206, IL-10, transforming growth factor (TGF)-β, and matrix metalloproteinases (MMPs), are associated with wound healing, immunosuppression, tumor invasion, and therapeutic resistance. As a major cellular component of the tumor microenvironment, MΦ promote metastasis through multiple mechanisms, including extracellular matrix remodeling, suppression of immune surveillance, facilitation of cancer cell dissemination and metastatic colonization, promotion of angiogenesis, and enhancement of BCa cell invasiveness through the induction of epithelial–mesenchymal transition (EMT) (4,6–10). Despite their well-established roles in cancer metastasis, the molecular determinants that govern the pro-metastatic phenotypes and functions of MΦ, particularly during their interactions with BCa cells, remain incompletely understood.

Scavenger receptor A (SRA/CD204) is an immune pattern recognition receptor predominantly expressed by cells of myeloid origin, particularly MΦ. Extensive studies, including our own, have demonstrated its pleiotropic roles in various physiological and pathological processes, including tissue homeostasis, pathogen clearance, cardiovascular diseases, autoimmune disorders, and antitumor immunity (11–18). SRA is also commonly recognized as a marker associated with M2-like MΦ (11). Recent studies in primary BCa tissues have shown that elevated SRA expression in tumor-associated MΦ (TAMs) correlates with poor prognosis in patients with BCa (19,20). However, whether and how macrophage-associated SRA contributes to the regulation of BCa metastasis remains largely unexplored.

In the present study, we investigated MΦ-associated SRA as a potential key regulator of BCa lung metastasis using both experimental and spontaneous metastasis models. Our findings uncover two complementary mechanisms through which SRA promotes metastasis. First, SRA-expressing MΦ enhance EMT-associated features and CXCL1-dependent invasiveness of BCa cells. Second, SRA maintains a tumor-promoting MΦ phenotype while limiting MΦ-mediated activation of natural killer (NK) cells, thereby compromising innate immune control of BCa metastases. Furthermore, our proof-of-concept studies demonstrate that pharmacological inhibition or antibody-mediated blockade of SRA significantly reduces metastatic burden. Collectively, these findings identify SRA as a key regulator of MΦ–tumor cell crosstalk and innate immune responses during BCa lung colonization, highlighting SRA as a potential therapeutic target for preventing or treating BCa metastasis.

## 2. Materials and Methods

### 2.1 Animals and Cell Lines

C57BL/6 and BALB/c mice were purchased from Envigo (Somerset, NJ). SRA^⁻/⁻^, LysM-Cre, and FVB/N-Tg(MMTV-PyMT)634Mul/J mice were obtained from The Jackson Laboratory (Bar Harbor, ME). SRA^ˡᵒˣ/ˡᵒˣ^ mice were generated by the Virginia Commonwealth University (VCU) Transgenic/Knockout Mouse Core. All animal procedures were conducted in accordance with protocol AD20158 approved by the VCU Institutional Animal Care and Use Committee (IACUC).

The murine mammary carcinoma cell line E0771-Luc was kindly provided by Dr. Paula Bos (VCU). Luciferase-expressing murine mammary carcinoma 4T1 cells (4T1-Luc) were generated in our laboratory. Tumor cells were maintained in Dulbecco’s Modified Eagle Medium (DMEM) supplemented with 10% FBS, 100 U/mL penicillin, and 100 µg/mL streptomycin at 37 °C in a humidified 5% CO₂ atmosphere. All cell lines were routinely tested and confirmed to be free of mycoplasma and other pathogens using a PCR-based Mycoplasma Detection Kit (ATCC).

### 2.2 Reagents and Antibodies

Rhein and fucoidan were purchased from Sigma-Aldrich (St. Louis, MO), and D-luciferin was purchased from Gold Biotechnology (Olivette, MO). For flow cytometry analysis, anti-mouse monoclonal antibodies (mAbs) against CD11b (clone M1/70), F4/80 (T45-2342), CD45 (I3/2.3), MHC II (M5/114.15.2), iNOS (CXNFT), Arg1 (A1exF5), CD206 (C068C2), IFN-γ (XMG1.2), CD4 (GK1.5), CD8 (53-6.7), CD25 (PC61), NK1.1 (PK136), CD107a (1D4B), CD69 (H1.2F3) and CD11c (N418), as well as rat IgG2a (MRG2a-83) and rat IgG2b (RTK4530) isotype controls, were purchased from BioLegend (San Diego, CA). For Western blot analysis, anti-mouse E-cadherin (4A2), N-cadherin (13A9), and vimentin (5G3F10) antibodies were obtained from Cell Signaling Technology (Danvers, MA). IL-12 and IL-15 ELISA kits and recombinant IFN-γ were purchased from BioLegend. CXCL1 ELISA kit was purchased from R&D Systems (Minneapolis, MN). Anti-NK1.1, anti-CXCL1 and anti-CXCL5 neutralizing antibodies were purchased from BioXcell (Lebanon, NH).

### 2.3 Hybridoma Generation and Antibody Purification

Six-week-old female BALB/c mice were immunized subcutaneously with 25 µg of recombinant SRA protein emulsified 1:1 (v/v) in Complete Freund’s Adjuvant (Sigma-Aldrich), followed by two booster injections of antigen in Incomplete Freund’s Adjuvant at 2-week intervals. Mice displaying the highest antigen-specific titers received a final intraperitoneal boost of antigen in sterile PBS 3 days before cell fusion. Splenocytes were harvested aseptically and fused with murine myeloma cells (Sp2/0-Ag14; ATCC) at a 5:1 splenocyte-to-myeloma ratio using 50% (w/v) polyethylene glycol 1500 (PEG 1500; Roche). Fused cells were resuspended in selective HAT medium (RPMI-1640 supplemented with 15% FBS, 2 mM L-glutamine, 100 U/mL penicillin, 100 µg/mL streptomycin, 100 µM hypoxanthine, 0.4 µM aminopterin, and 16 µM thymidine) and plated into 96-well flat-bottom plates at 1 × 10⁵ cells/well. Stable, high-producing clones (including clone 3D11) following ELISA-based screening were subcloned twice and cryopreserved in liquid nitrogen. Anti-SRA hybridoma cells were adapted to and expanded in serum-free medium. Monoclonal IgG was purified by Protein G affinity chromatography on an ÄKTA pure™ chromatography system (Cytiva, Marlborough, MA). Antibody purity (exceeding 95%) was verified by Coomassie-stained SDS-PAGE, and concentration was determined by absorbance at 280 nm (A_280_) on a NanoDrop spectrophotometer. The biological activity of 3D11 was assessed for its ability to block the uptake of oxidized low-density lipoprotein labeled with Dil that was obtained from Thermo Fisher Scientific (Waltham, MA).

### 2.4 Migration, Invasion, and Cytokine Multiplex Assays

These assays were performed in 24-well transwell chambers containing 8-µm pore polycarbonate membranes (Corning Falcon). Membranes were pre-coated with Matrigel for invasion assays or left uncoated for migration assays. Mouse bone marrow-derived MΦ (BMDMs), prepared as previously described (18), were seeded into the lower chamber in 500 µL of DMEM supplemented with 10% FBS, and E0771 cells (1 × 10⁵) suspended in 300 µL of serum-free DMEM were seeded into the upper chamber. To assess the impact of SRA blockade, an SRA-neutralizing antibody (clone 3D11, 1 µg/mL), fucoidan (50 µg/mL) or Rhein (10 µM) was added to the lower chamber. After 48h of incubation, invaded cells on the lower surface were fixed with 4% formaldehyde in PBS, stained with 0.5% crystal violet for 20 min, and imaged using a 20× objective. After 24h of incubation, non-migrated cells on the upper surface of the membrane were gently removed with a cotton swab. Migrated cell numbers were fixed and stained as well. Invaded and migrated cells were quantified by averaging counts from at least five random fields per membrane across three independent experiments performed in triplicate. Cytokine and chemokine profiling was performed using a Mouse Cytokine Array Kit (R&D Systems, Cat. #ARY006) according to the manufacturer’s instructions. After co-culture with E0771 cells at a 1:1 ratio in Matrigel-coated transwell plates, MΦ were treated with brefeldin A (BFA; 10 µg/mL) for the final 4 h, then harvested and lysed. Total protein lysate (200 µg) was applied to each array membrane. Spot intensities were quantified by densitometry using ImageJ and normalized to the internal reference spots.

### 2.5 Tumor Studies

To establish experimental lung metastases, mice were injected intravenously (i.v.) with 2 × 10⁵ E0771-Luc cells on day 0. For macrophage depletion, 200 µl clodronate liposomes (CL) purchased from FormuMax Scientific (Sunnyvale, CA) were administered 1 day prior to cell inoculation. For NK cell depletion, an anti-NK antibody was administered every other day for the first three doses, followed by weekly administration thereafter. For anti-SRA treatments, mice received either 3D11 (200 µg/mouse) every 3 days or 50 mg/kg Rhein every other day. To assess metastatic potential of BCa cells altered by macrophage conditioning, tumor cells were recovered after co-culture with MΦ at a 1:1 ratio for 24 h and subjected to i.v. injection to naïve mice. Metastatic progression in the lungs was monitored using an IVIS Spectrum bioluminescence imaging system (PerkinElmer, Shelton, CT).

For orthotopic tumor studies, E0771-Luc cells were injected into the fourth mammary fat pad of mice. Mice were euthanized on day 21, and lungs were harvested for analyses of metastatic burden and immune profile. In some cases, primary tumors were surgically resected 2 weeks post-implantation, and subsequent spontaneous lung metastases were tracked by bioluminescence imaging. In the spontaneous MMTV-PyMT model, FVB/N-Tg(MMTV-PyMT)634Mul/J mice received the Rhein treatment at 10 weeks of age and continued every other day for 6 weeks. For the analysis of lung-infiltrating immune cells, lungs were enzymatically dissociated with collagenase D (10 µg/mL) and DNase I (100 µg/mL) using a gentleMACS Octo Dissociator (Miltenyi Biotec, CA). Single-cell suspensions were enriched by Percoll density gradient centrifugation and stained with fluorochrome-conjugated antibodies as previously described (21) .

### 2.6 Natural killer (NK) Cell Cytotoxicity and Activation Assays

NK cells were isolated from mice bearing lung metastases using the EasySep™ Mouse NK Cell Isolation Kit from STEMCELL Technologies (Vancouver, BC, Canada) and cultured in α-MEM supplemented with 250 IU/mL recombinant IL-2 at 37 °C in 5% CO₂ for 18 h. Tumor cells were plated in U-bottom 96-well plates and co-cultured with NK cells at the indicated effector-to-target ratios for 16 h. Culture supernatants were collected, and cytotoxicity was quantified by measuring lactate dehydrogenase (LDH) release using the CytoTox 96 Non-Radioactive Cytotoxicity Assay (Promega, Madison, WI). To evaluate NK cell activation by MΦ, splenic NK cells from naïve mice were co-cultured with MΦ sorted from tumor-bearing lungs of mice at a 1:1 ratio for 24 h. Cells were then stained with Abs and analyzed by flow cytometry.

### 2.7 Quantitative Real-Time PCR (qRT-PCR) and Bulk RNA-sequencing (seq)

Total RNA was isolated using TRIzol Reagent (Thermo Fisher Scientific). Reverse transcription and qRT-PCR were performed using gene-specific primers and FAM-labeled TaqMan probe sets (Thermo Fisher Scientific). Relative gene expression was normalized to β-actin (*Actb*) and calculated using the 2⁻ΔΔCt method. RNA-seq data were sequenced on the Illumina NovaSeq X Plus platform (Novogene). Raw data was processed using Nextflow nf-core/rnaseq pipeline (v.3.27.0), which performs QC, adapter and quality trimming, alignment to the mouse reference genome GRCm39 (UCSC mm39) with GENCODE vM39 basic gene annotation using STAR v2.7.11b, and gene-level quantification using RSEM v1.3.1. Differential gene expression analysis was conducted using Bioconductor package edgeR v4.10.1 in R v4.6.0. P-values were adjusted for multiple testing using the Benjamini-Hochberg false discovery rate (FDR). Genes exhibiting statistically significant changes (FDR < 0.05) were further analyzed using downstream bioinformatics approaches. Heatmaps of gene signatures (log2(TPM + 1), row-standardized) were generated using the pheatmap v1.0.13 R package.

Gene Set Enrichment Analysis (GSEA) was performed on the log2FC-sorted gene lists using the GSEA function of the clusterProfiler v4.20.0 R package. Gene signatures including mouse Hallmark (MH), curated (M2), Gene Ontology (M5), cell type signature (M8), and the human oncogenic signature collection (C6) mapped to mouse orthologs were obtained from the mouse Molecular Signatures Database (MSigDB v2026.1) using msigdbr v26.1.0. Enrichment p-values were adjusted using the Benjamini-Hochberg FDR. GSEA results (directional significance defined as sign(NES) × -log10(FDR)) for the selected pathways were visualized as dot plots using the ggplot2 v4.0.3 R package.

### 2.8 Statistical Analysis

Data are expressed as means ± standard errors of means (SEM). Comparisons between two groups were performed using an unpaired two-tailed Student’s *t*-test and multiple groups were performed using one-way ANOVA with post-hoc test. Tumor growth curves over time were compared by two-way repeated-measures ANOVA, and survival curves were evaluated using the log-rank (Mantel–Cox) test. All statistical analyses were performed using GraphPad Prism (version 11), with *P* values less than 0.05 considered statistically significant.

## 3. Results

### 3.1 SRA drives experimental BCa metastasis by shifting lung MΦ toward a M2-like phenotype

Although SRA elevation on primary tumor-associated MΦ is associated with poor clinical prognosis in BCa (19), its potential changes in lung metastases-associated MΦ requires elucidation. The GSE313152 single-cell RNA-seq dataset includes metastatic lung and normal lung tissues from the same patient with metastatic BCa (22), allowing a paired, single-patient comparison. We observed that human macrophage scavenger receptor 1 (MSR) or SRA expression in MΦ from the metastatic lesions was significantly higher than that in their counterparts from normal lung tissue (**Fig. 1A**). In a mouse BCa metastasis model, SRA protein expression and *Msr1* transcript levels were significantly elevated in lung MΦ and lung tissue, respectively, derived from mice bearing pulmonary metastases compared with normal lungs from tumor-free mice (**Fig. 1B**). The pulmonary metastases appeared to reprogram the lung environment toward an anti-inflammatory or immunosuppressive state, as shown by upregulation of the genes *Il10* and *Arg1* (**Supplementary Fig.1**).

**Figure 1.**
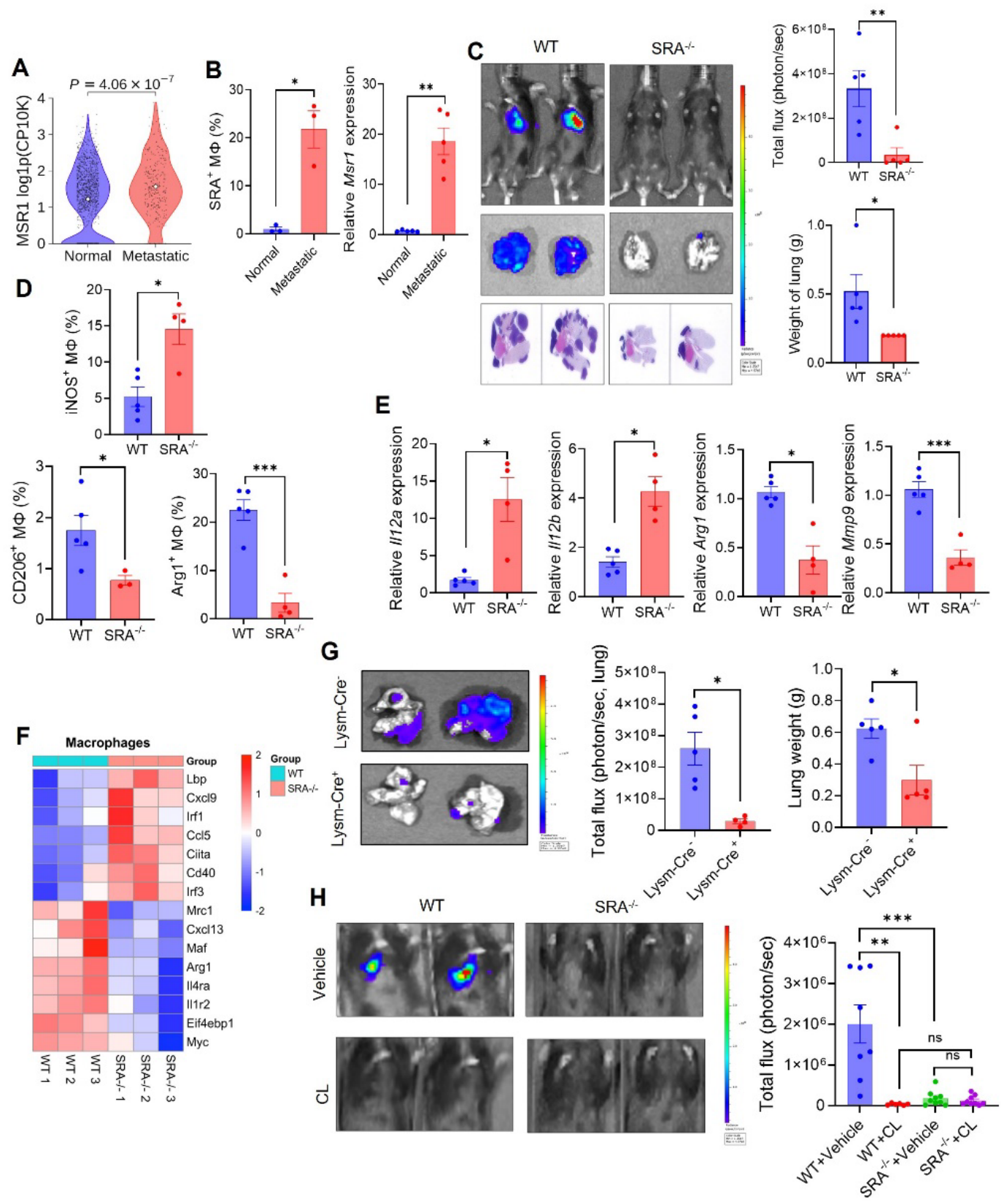
Loss of SRA suppresses experimental BCa lung metastasis through macrophages (MΦ) reprogramming. **(A)** The dataset GSE313152 was used to examine the MΦ expression of MSR1 through the analysis of single-cell RNA sequencing data from human BCa lung metastases and normal lung tissue from the same patient. **(B)** Wild-type (WT) mice (n=5) were injected intravenously (i.v.) with E0771-Luc tumor cells, and untreated mice served as naïve controls. Lung tissues were harvested to evaluate SRA expression on MΦ by flow cytometry and *Msr1* transcript levels by qRT-PCR. **(C)** WT and SRA^-/-^ mice (n=5) were injected i.v. with E0771-Luc cells (2 × 10⁵) on day 0, monitored by IVIS bioluminescence imaging, and euthanized on day 21. **(D)** Lung-infiltrating MΦ were assessed by flow cytometry. **(E)** Relative transcript levels of MΦ effector or immunosuppressive genes in lung tissues were measured by qRT-PCR. **(F)** Bulk RNA-seq was performed on lung tissues, and a heatmap of differentially expressed MΦ-related genes was generated in R. **(G)** LysM-Cre⁺/SRA^lox/lox^ and LysM-Cre⁻/SRA^lox/lox^ control mice (n=5) were injected i.v. with E0771-Luc cells, followed by IVIS imaging for lung metastasis. **(H)** WT and SRA^-/-^ mice were depleted of MΦ using clodronate liposomes prior to i.v. injection of E0771-Luc cells. Data are presented as mean ± SEM (statistical test: unpaired two-tailed Student’s *t*-test). Data are representative of at least three independent experiments. *, *P* < 0.05; **, *P* < 0.01; ***, *P* < 0.001; ****, *P* < 0.0001; ns, not significant.

To investigate the role of SRA during the later stages of BCa metastasis, specifically tumor cell seeding and colonization at distant organs, we employed an experimental lung metastasis model via i.v. injection of BCa cells. Genetic ablation of SRA (SRA^-/-^) strongly reduced pulmonary metastatic burden compared with wild-type (WT) controls (**Fig. 1C**). Flow cytometric profiling of metastatic lungs revealed a significant increase in iNOS⁺ MΦ alongside a decrease in CD206^+^ or Arg1⁺ MΦ in SRA^-/-^mice (**Fig. 1D**), suggesting a phenotypic polarization toward an M1-like state. Consistent with this phenotypic shift, qRT-PCR analysis demonstrated significant upregulation of immune effector genes (*Il12a, Il12b*) and concurrent downregulation of immunosuppressive and pro-angiogenic genes (*Arg1, Mmp9*) in SRA^-/-^ tumor-bearing lungs relative to WT controls (**Fig. 1E**). Bulk RNA-seq of metastatic lung tissues further confirmed distinct MΦ-associated transcriptional signatures between WT and SRA^-/-^ mice (**Fig. 1F**), indicating that SRA loss reshapes MΦ activation within the metastatic niche and reprograms the lung environment.

Because SRA is predominantly expressed on myeloid cells, we next determined whether the pro-metastatic function of SRA is myeloid cells-especially MΦ-intrinsic. Conditional deletion of SRA in MΦ (LysM-Cre⁺/SRA^ˡᵒˣ/ˡᵒˣ^) significantly decreased lung metastases following i.v. BCa cell inoculation compared with LysM-Cre⁻/SRA^ˡᵒˣ/ˡᵒˣ^ littermate controls (**Fig. 1G**). Furthermore, systemic MΦ depletion with clodronate liposomes (CL), which preferentially eliminates monocyte-derived macrophages while largely sparing certain tissue-resident subsets (23), markedly reduced lung metastases and abolished the metastatic difference between WT and SRA^-/-^ cohorts (**Fig. 1H**). Collectively, these findings establish MΦ as the primary cellular mediators of SRA-driven BCa lung metastasis.

### 3.2 SRA promotes spontaneous BCa metastasis in orthotopic models

We next utilized an orthotopic E0771 mammary fat pad model, which reproducibly generates detectable pulmonary metastases within 4-5 weeks in C57BL/6 mice (24,25). Primary tumor growth did not differ significantly between WT and SRA^-/-^ hosts (**Fig. 2A**), which permits specific examination of SRA effect on BCa metastasis. Notably, SRA deficiency caused a pronounced reduction in lung metastatic burden (**Fig. 2B**), which was substantiated by clonogenic colony-formation assays using single-cell suspensions from dissociated lungs (**Fig. 2C**). Reduced metastasis in the absence of SRA coincided with fewer lung-infiltrating MΦ and elevation of the classically activated (M1-like) marker MHC II and iNOS as well as concurrently decreased expression of the M2-like marker CD206 in MΦ (**Fig. 2D**). In parallel, transcript level of M1-associated *Tnfa* was significantly higher whereas those of M2-associated (*Arg1*, *Il10*) and pro-angiogenic (*Mmp2, Vegfa*) genes were lower in SRA^-/-^ lungs than in their WT counterparts (**Fig. 2E**), supporting a shift toward an M1-like, anti-angiogenic microenvironment.

**Figure 2.**
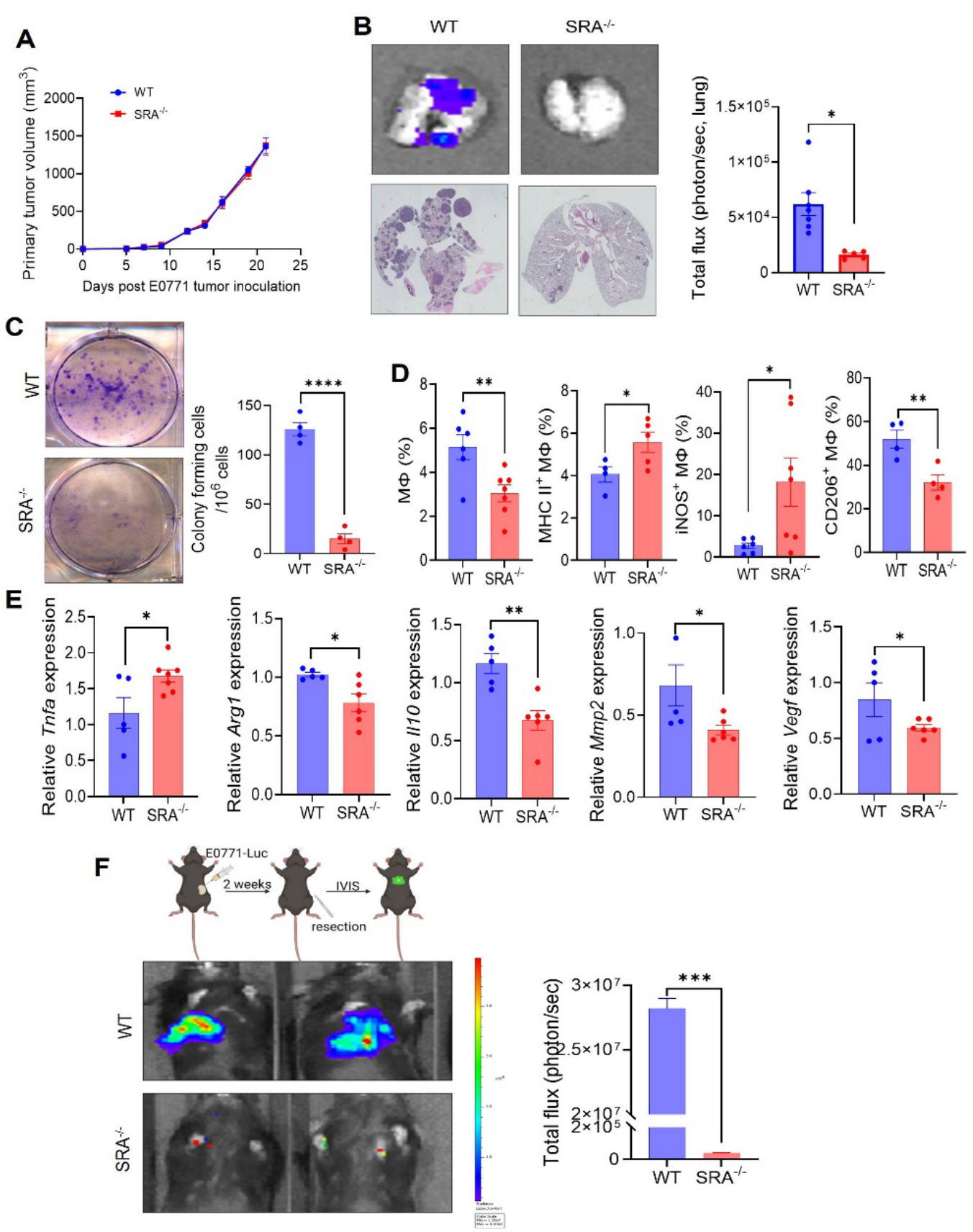
SRA loss suppresses spontaneous BCa lung metastasis in orthotopic and post-resection models. WT and SRA^-/-^ mice (n=6) were injected orthotopically into the mammary fat pad with E0771-Luc cells on day 0 and euthanized on day 21. **(A)** Primary tumor volume was measured over time. **(B)** Spontaneous lung metastasis was evaluated by IVIS bioluminescence imaging and H&E staining. **(C)** Metastatic tumor burden in dissociated lung single-cell suspensions was quantified by clonogenic (colony-formation) assay. **(D)** Lung-infiltrating MΦ abundance and M1/M2 polarization markers were analyzed by flow cytometry. **(E)** Transcript levels of M1/M2-associated or pro-angiogenic genes in lung tissues were measured by qRT-PCR. **(F)** E0771-Luc cells were implanted into the fourth mammary fat pad of WT and SRA^-/-^ mice (n=5); following surgical resection of primary tumors, lung metastases were monitored by IVIS imaging. Data are presented as mean ± SEM (statistical test: two-way repeated-measures ANOVA and unpaired two-tailed Student’s *t*-test). Data are representative of at least three independent experiments. *, *P* < 0.05; **, *P* < 0.01; ***, *P* < 0.001; ****, *P* < 0.0001.

To further assess the role of SRA in a clinically relevant post-surgical setting, orthotopic E0771-Luc primary tumors were surgically resected once they reached 200 mm³ (∼2 weeks after tumor implantation), and subsequent lung metastases were monitored by IVIS imaging. By 7 weeks post-resection, WT mice developed extensive pulmonary metastases, whereas SRA^-/-^ mice exhibited substantially reduced metastatic outgrowth (**Fig. 2F**). Together, these results demonstrate that SRA deficiency suppresses orthotopic mammary tumor metastasis independently of primary tumor growth by remodeling the metastatic lung immune microenvironment.

To examine the impact of SRA on spontaneous pulmonary metastasis, we also crossed SRA^-/-^ mice with MMTV-PyMT transgenic mice, which recapitulate multistage human BCa progression (26). Homozygous SRA^-/-^MMTV-PyMT mice exhibited significantly delayed mammary tumor onset, prolonged overall survival, and reduced lung metastases (**Supplementary Fig. S2A-C**), supporting an important role of SRA in BCa development and progression. However, because delayed primary tumor initiation can confound the interpretation of spontaneous metastatic spread, this model alone could not uncouple direct effects of SRA on the metastatic niche from differences in primary tumor kinetics.

### 3.3 MΦ-derived CXCL1 mediates SRA-dependent BCa invasion and metastasis

To examine how SRA-expressing TAMs influence the invasive behavior of mammary tumor cells, we performed transwell invasion and migration assays with E0771 cells in the upper chamber and BMDMs in the lower chamber. Whereas WT MΦ strongly promoted E0771 cell invasion relative to tumor cells cultured alone, SRA^-/-^ MΦ exhibited a markedly impaired capacity to drive invasion (**Fig. 3A**) and migration (**Fig. 3B**). Exposure of E0771 tumor cells to WT MΦ induced elevation of vimentin and N-cadherin, characteristic of EMT (**Fig. 3C**). In contrast, tumor cell exposure to SRA^-/-^ MΦ resulted in downregulation of these EMT-related molecules (**Fig. 3C**). Moreover, E0771 cells pre-conditioned by co-culture with WT MΦ formed significantly greater lung metastases upon i.v. injection into WT recipient mice than tumor cells pre-conditioned with SRA^-/-^ MΦ (**Fig. 3D**), despite no differences in tumor cell proliferation *in vitro* (**Supplementary Fig. S3**). Consistent with these *in vitro* observations, gene set enrichment analysis of bulk RNA-seq data from experimental metastatic lungs revealed significant downregulation of EMT-upregulated signatures ("Jechlinger Epithelial to Mesenchymal Transition Up," "Gotzmann Epithelial to Mesenchymal Transition Up," and "Hollern EMT Breast Tumor Up") and concurrent upregulation of EMT-suppressed gene sets in SRA^-/-^ lungs compared with WT controls (**Fig. 3E**). These results suggest that SRA loss in MΦ reduces the invasive phenotype of BCa cells.

**Figure 3.**
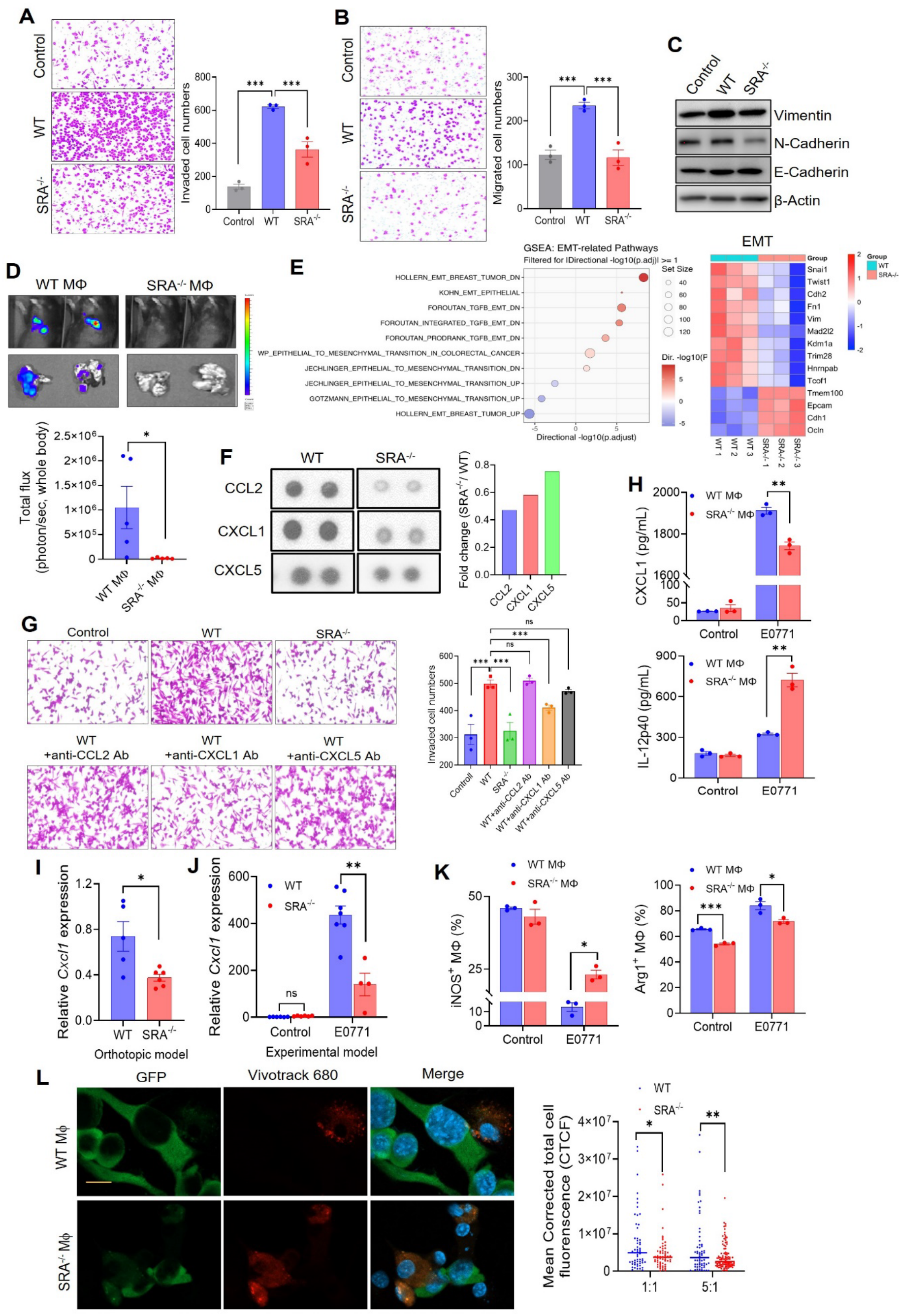
SRA-expressing MΦ promote BCa invasiveness and lung metastasis via CXCL1 production. **(A)** E0771 cells were seeded in the upper inserts of matrigel-coated transwell plates with equal numbers of WT or SRA^-/-^ bone marrow-derived MΦ (BMDMs) in the lower chambers, and invaded tumor cells were stained and quantified after 48 h. **(B)** Tumor cell migration across uncoated transwell inserts was quantified 24 h after co-culture. **(C)** Following co-culture, and invaded E0771 tumor cells were harvested for immunoblotting of EMT-related proteins. **(D)** After co-culture with BMDMs, E0771 cells were retrieved from the inserts, and injected i.v. into WT recipient mice (n=5). **(E)** Bulk RNA-seq of metastatic lung tissues from SRA^-/-^ and WT mice was subjected to gene set enrichment analysis (GSEA) of EMT-related MSigDB pathways, and a heatmap of EMT-associated genes was generated in R. **(F)** After co-culture with E0771 cells, MΦ lysates were profiled using a multiplex cytokine array. **(G)** E0771 cell invasion in co-culture with MΦ was assessed in the presence of neutralizing antibodies against CCL2, CXCL1, or CXCL5. **(H)** Culture supernatants from MΦ-E0771 cell co-culture were analyzed for CXCL1 and IL-12 secretion by ELISA. Relative *Cxcl1* transcript levels were quantified by qRT-PCR in lung tissues from WT and SRA^-/-^ mice bearing orthotopic mammary tumors **(I)** or experimental lung metastases **(J)**. **(K)** WT or SRA^-/-^ BMDMs were co-cultured with E0771 cells, and MΦ polarization markers (iNOS and Arg1) were analyzed by flow cytometry. (**L**) WT or SRA⁻^/^⁻ BMDMs were stained with VivoTrack 680 and cocultured with E0771-GFP cells at different ratios for 24 hours on culture slides. Cells were fixed and imaged with a Zeiss LSM 910 confocal microscope. Data are presented as mean ± SEM (statistical test: unpaired Student’s *t*-test). Data are representative of at least three independent experiments. *, *P* < 0.05; **, *P* < 0.01; ***, *P* < 0.001; ns, not significant.

To identify secreted mediators underlying the SRA-supported BCa invasion, we performed a multiplex cytokine array on lysates from WT and SRA^-/-^ MΦ after transwell co-culture with E0771 cells (**Fig. 3F)**. Abundance of several cytokines and chemokines was decreased in SRA^-/-^ MΦ compared with WT controls, including invasion-associated factors such as CXCL1, CXCL5 and CCL2, as well as M2-associated cytokines IL-10 and IL-11, IL-13 (**Supplementary Fig. S4A**). Meanwhile, in SRA^-/-^ MΦ, the levels of CD40 and IL-1α are elevated (**Supplementary Fig. S4A**); both factors can drive pro-inflammatory reprogramming, shifting the cells toward an anti-tumor phenotype. Given that chemokine signals have been implicated in BCa metastasis (27), we sought to examine the potential involvement of the chemokines in SRA-facilitated tumor invasion.

Functional Ab blockade revealed that neutralization of CXCL1-but not CCL2 or CXCL5-abrogated WT MΦ-enhanced E0771 invasion (**Fig. 3G**), identifying MΦ-derived CXCL1 as a key driver of SRA-dependent invasion. This finding is also supported by a recent study showing that MΦ-derived CXCL1 promotes BCa metastasis (28). *In vivo*, *Cxcl1* expression was highly elevated in mammary tumor–bearing lungs compared with normal lungs (**Supplementary Fig. S4B**). In SRA^-/-^ MΦ co-culture supernatants, reduced levels of CXCL1 were seen alongside increased levels of the Th1-polarizing cytokine IL-12 when compared with WT cells (**Fig. 3H**). Consistently, *Cxcl1* mRNA expression was significantly reduced in SRA^-/-^ lungs in both orthotopic (**Fig. 3I**) and experimental (**Fig. 3J**) metastasis models.

Because environmental cues govern MΦ polarization along the pro-inflammatory M1 to pro-tumorigenic M2 spectrum (29), we next examined whether SRA directly regulates MΦ polarization in response to tumor-derived signals. Following transwell co-culture with E0771 cells, SRA^-/-^ MΦ expressed higher levels of iNOS and lower levels of Arg1 than WT counterparts (**Fig. 3K**), consistent with our data from the multiplex cytokine array. Additionally, treatment with E0771 tumor-conditioned medium (TCM) elicited a similar shift toward an iNOS^high^Arg1ˡᵒʷ phenotype in SRA^-/-^ MΦ (**Supplementary Fig. S4C**), suggesting that SRA directs M2-like differentiation in response to tumor cues. We also examined whether SRA-altered phenotypic MΦ polarization is associated with a change in their antitumor capacity, a core innate immune mechanism for eliminating malignant cells (30). Indeed, incubation of SRA^-/-^ MΦ with GFP-expressing E0771 cells significantly decreased tumor cell numbers, based on reduced GFP fluorescence when compared to WT cells (**Fig. 3L**). This was further supported by an independent assay for MΦ-induced tumor cell killing (**Supplementary Fig. S4D**) and time-lapse video microscopy analysis of MΦ-E0771 cell interaction (**Supplementary Fig. S4E**). Thus, SRA modulates multiple effector and pro-invasive macrophage functions during BCa metastasis.

### 3.4 SRA loss in MΦ reprograms NK cells toward an effector phenotype

NK cells act as a primary early defense against BCa metastasis, capable of clearing disseminating tumor cells before their functional impairment within established metastatic niches (31,32). In support of this, the transcript levels of the *Il15,* a key molecule for NK cell survival and effector activation (33), were significantly decreased in metastases-bearing lungs compared with normal lungs (**Supplementary Fig. S5A**). Strikingly, the heatmap profile from our bulk RNA-seq analysis revealed broad elevation in NK cell-related gene expression in SRA^-/-^ metastatic lungs compared with WT lungs (**Fig. 4A**), which prompted us to examine a novel role of SRA for immune remodeling within the metastatic niche. Flow cytometry showed that SRA loss increased total lung-infiltrating NK cells as well as activated IFN-γ⁺ and CD107a⁺ NK cell subsets (**Fig. 4B**), whereas CD4⁺ and CD8⁺ T cell frequencies were reduced in SRA^-/-^ lungs (**Supplementary Fig. S5B**). In agreement with enhanced NK cell activation, *Il15* and *Il18* transcript levels were significantly upregulated in SRA^-/-^ metastatic lung tissue (**Fig. 4C**). Direct functional assessment of NK cells sorted from E0771 metastases-bearing lungs showed that NK cells from SRA^-/-^ mice exerted significantly higher *ex vivo* cytotoxicity against E0771 target cells than those from WT mice (**Fig. 4D**). To test whether NK cells contribute to the anti-metastatic phenotype of SRA^-/-^ mice, we performed Ab-mediated NK cell depletion.

**Figure 4.**
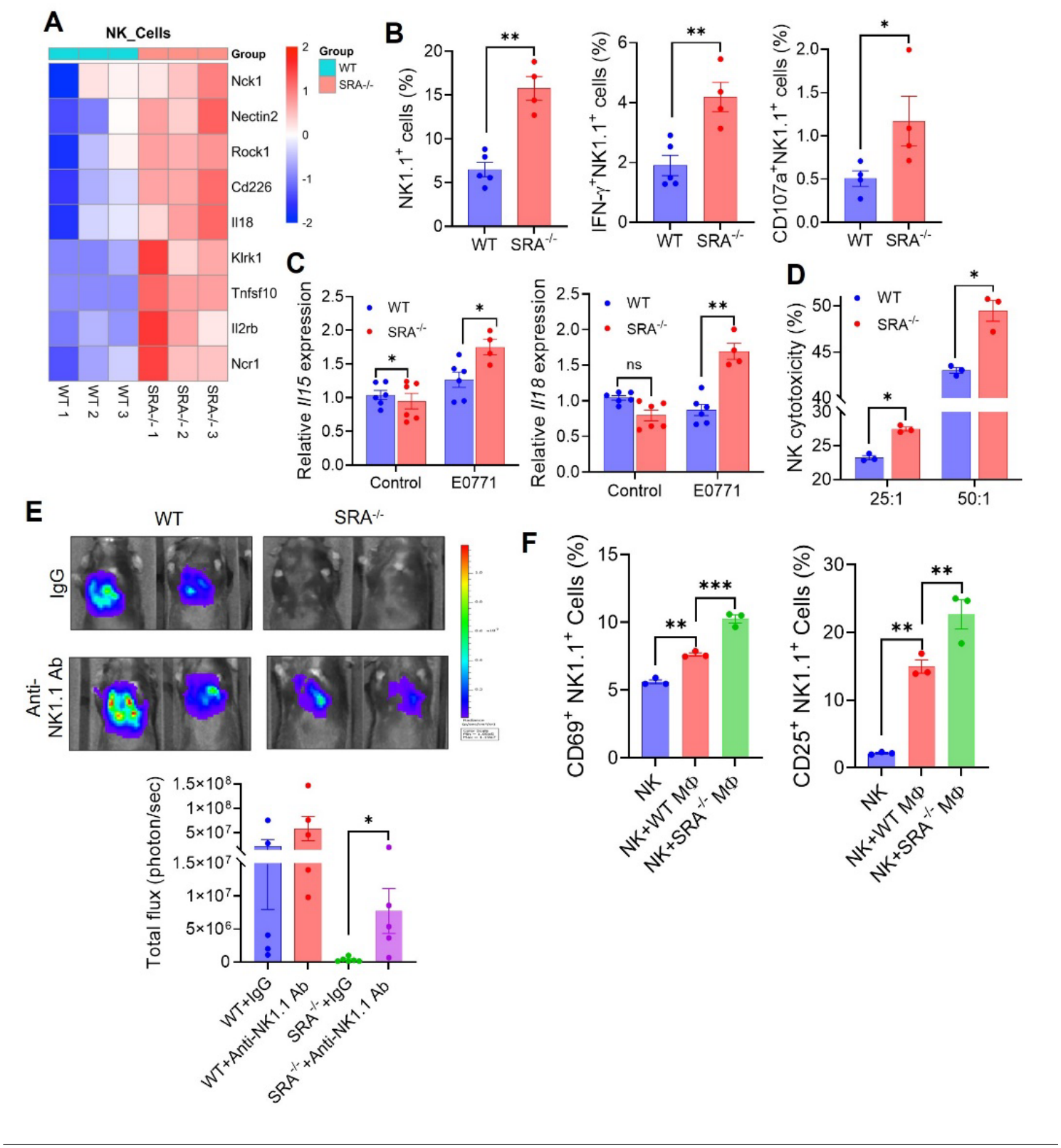
SRA-mediated immune remodeling of the metastatic lung microenvironment suppresses NK cell function. WT and SRA^-/-^ mice (n=5) were injected i.v. with E0771 cells on day 0 and euthanized on day 21. **(A)** Bulk RNA-seq was performed on metastatic lung tissues, and a heatmap of NK cell-associated signature genes was generated in R. **(B)** Total and activated (IFN-γ⁺ or CD107a⁺) lung-infiltrating NK cell populations were quantified by flow cytometry. **(C)** Relative *Il15* and *Il18* transcript levels in metastatic lungs were measured by qRT-PCR. **(D)** NK cells were isolated from the lungs of E0771-Luc tumor-bearing WT and SRA^-/-^ mice, and ex vivo cytotoxicity against E0771-Luc target cells was measured at the indicated effector-to-target ratios by LDH release assay. **(E)** WT and SRA^-/-^ mice (n=5) were injected i.v. with E0771-Luc cells on day 0. NK cells were depleted using an anti-NK1.1 antibody administered 1 day prior to tumor inoculation, every other day for the first three doses, and weekly thereafter; lung metastasis was monitored by IVIS imaging. **(F)** Splenic NK cells isolated from naïve mice were pre-treated with recombinant IL-2 (250 IU/mL) for 4 h and co-cultured for 24 h with MΦ sorted from E0771 tumor–bearing lungs. NK cell activation markers (CD69, CD25) were analyzed by flow cytometry. Data are presented as mean ± SEM (statistical test: unpaired Student’s *t*-test). Data are representative of at least three independent experiments. *, *P* < 0.05; **, *P* < 0.01; ***, *P* < 0.001.

Depletion of NK cells diminished the difference in lung metastatic burden between WT and SRA^-/-^ mice (**Fig. 4E**), suggesting that NK cells are at least partially responsible for metastasis suppression upon SRA loss. To establish the direct role of SRA for MΦ-mediated functional regulation of NK cells, we isolated SRA^-/-^ MΦ from metastatic lungs, followed by their co-culture with naive NK cells. We showed that SRA loss in MΦ enhanced their capacity to stimulate NK cells, as evidenced by elevated surface expression of CD69 and CD25 (**Fig. 4F**). Collectively, these data indicate that SRA-lacking MΦ acquires additional capacity to promote NK response to BCa metastases.

### 3.5 Therapeutic targeting of SRA leads to suppression of BCa metastases

To evaluate the translational potential of targeting SRA, we generated a panel of hybridoma clones producing anti-SRA monoclonal antibodies (mAbs) and selected clone 3D11 based on its specific reactivity with SRA (**Fig. 5A**) and its ability to block ligand binding for SRA on MΦ (**Fig. 5B**). In transwell invasion assays, antibody blockade of SRA with clone 3D11 significantly suppressed macrophage-driven E0771 cell invasion (**Fig. 5C**). Based on our previous work showing that fucoidan and Rhein act as chemical inhibitors of SRA (17,34,35), we also tested both compounds and found that each significantly inhibited MΦ-promoted BCa cell invasion (**Fig. 5D**). Both biological neutralization of SRA and pharmacological inhibition of SRA reduced CXCL1 levels in the culture supernatants (**Fig. 5E**) as verified by ELISA.

**Figure 5.**
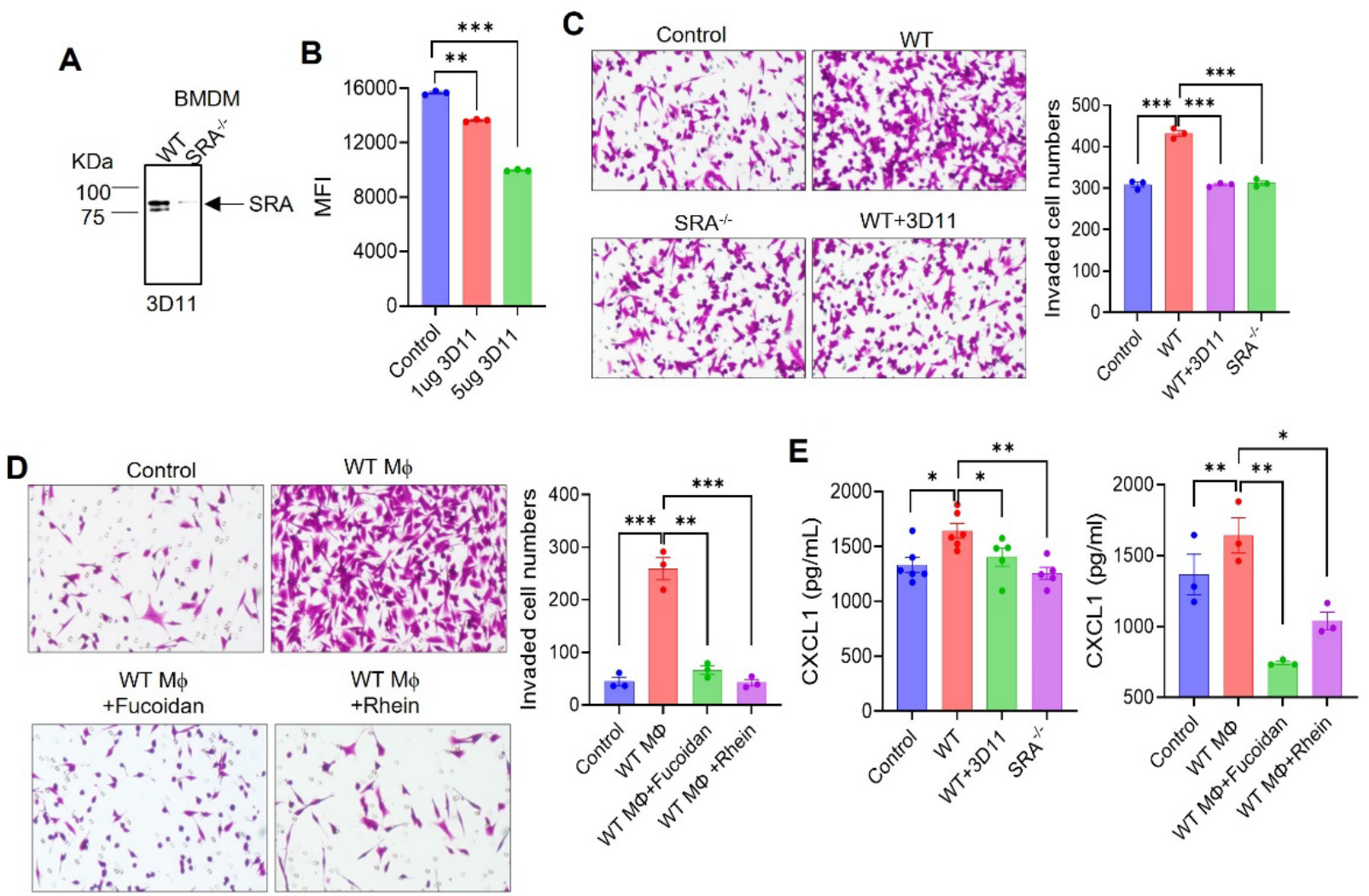
Antibody-mediated or pharmacologic blockade of SRA inhibits MΦ-driven BCa invasion. Specificity of the anti-SRA monoclonal antibody (mAb, clone 3D11) was confirmed by immunoblotting (**A**). To examine its biological activity, RAW264.7 MΦ were treated with 3D11 prior to addition of DiI-labeled oxidized low-density lipoprotein (oxLDL). DiI fluorescence was assessed by measuring the mean fluorescence intensity (MFI) and analyzed using FlowJo (**B**). E0771 cells were co-cultured in transwell invasion chambers with MΦ for 48 h in the presence or absence of 3D11 (1 µg/mL) (**C**), fucoidan (50 µg/mL) or Rhein (10 µM) (**D**). SRA^-/-^ BMDMs were used as controls. Representative images of stained inserts (left) and quantification of invaded cells (right) are shown. **(E)** CXCL1 protein concentrations in co-culture supernatants were quantified by ELISA. Data are presented as mean ± SEM (statistical test: one-way ANOVA with post-hoc test). Data are representative of at least three independent experiments. *, *P* < 0.05; **, *P* < 0.01; ***, *P* < 0.001.

Consistent with these *in vitro* results, systemic Rhein administration markedly suppressed experimental E0771-Luc lung metastasis *in vivo* (**Fig. 6A**) and significantly upregulated *Nos2*, *Il12b* and *Tnfa* gene transcripts in metastatic lungs, reflecting M1-like MΦ reprogramming (**Fig. 6B**). In an independent triple-negative mammary carcinoma model (4T1-Luc in BALB/c mice), Rhein similarly produced a pronounced reduction in pulmonary metastasis (**Fig. 6C**). Likewise, administration of the anti-SRA mAb 3D11 significantly suppressed experimental E0771-Luc lung metastasis (**Fig. 6D**), recapitulating the phenotype of SRA^-/-^ mice.

**Figure 6.**
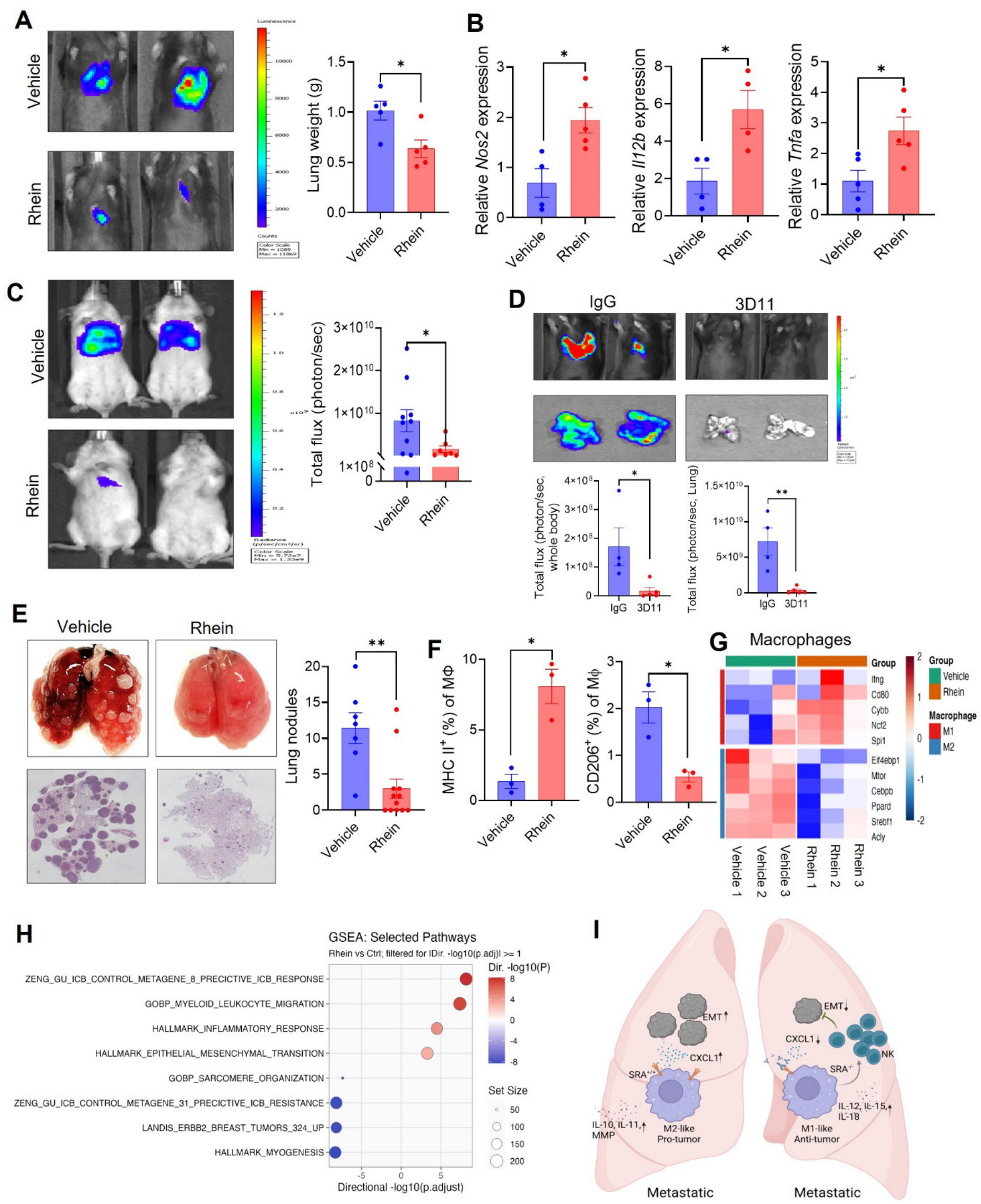
Therapeutic targeting of SRA inhibits experimental and spontaneous BCa lung metastasis in vivo. **(A)** WT and SRA^-/-^ mice (n=5) were injected i.v. with E0771-Luc cells on day 0 and treated intraperitoneally (i.p.) with Rhein (50 mg/kg) every other day. Lung metastasis was monitored by IVIS imaging. **(B)** Relative transcript levels of *Nos2*, *Il12b*, and *Tnfa* in lung tissues were measured by qRT-PCR. **(C)** BALB/c mice (n=10) were injected i.v. with 4T1-Luc cells (1 × 10⁴) on day 0 and received daily Rhein treatment 48 h later. **(D)** WT and SRA^-/-^ mice (n=5) were injected i.v. with E0771-Luc cells and treated i.p. with 3D11 (200 µg/mouse) every 3 days. **(E)** FVB/N-MMTV-PyMT mice (n=4) were treated with Rhein every other day starting at 10 weeks of age and euthanized at 16 weeks of age to quantify spontaneous lung metastases. **(F)** Lung-infiltrating MΦ phenotypes (MHC II, CD206) were characterized by flow cytometry. Bulk RNA-seq was performed on lung tissues a heatmap of MΦ-related genes was generated in R **(G)**, and enriched immune and tumor-associated pathways were evaluated by GSEA **(H)**. **(I)** Schematic model illustrating that SRA promotes BCa lung metastasis by orchestrating tumor-MΦ crosstalk to enhance BCa invasiveness and dampen innate immune surveillance in the metastatic niche (created with BioRender). Data are presented as mean ± SEM (*n* = 10 mice per group; statistical test: unpaired Student’s *t*-test). Data are representative of at least three independent experiments. *, *P* < 0.05; **, *P* < 0.01.

Finally, we assessed Rhein efficacy in the spontaneous MMTV-PyMT model. Rhein treatment significantly reduced spontaneous pulmonary metastatic burden compared with vehicle-treated controls (**Fig. 6E**) without altering primary tumor burden (**Supplementary Fig. S6A**). Although treated mice displayed a significant reduction in lung-infiltrating MΦ (**Supplementary Fig. S6B**), these MΦ exhibited an M1-skewed MHC II^high^ or CD206ˡᵒʷ phenotype (**Fig. 6F**). Bulk RNA-seq of metastatic lungs corroborated that SRA inhibition remodeled the tumor microenvironment (**Supplementary Fig. S6C**), shifted MΦ from an M2-like to an M1-like transcriptional state (**Fig. 6G**), enhanced NK cell activation signatures (**Supplementary Fig. S6D**), and attenuated EMT pathways (**Supplementary Fig. S6E**). GSEA pathway analysis further confirmed increased antitumor immune infiltration and reduced tumor-promoting gene signatures following SRA inhibition (**Fig. 6H; Supplementary Fig. S6F**). Together, these data demonstrate that targeting SRA in lung-associated MΦ reprograms the metastatic niche by driving M1-like polarization, enhancing MΦ-mediated NK cell activation, and attenuating EMT programs to restrain BCa lung metastasis (**Fig. 6I**).

## 4. Discussion

Although the critical roles of MΦ in promoting cancer invasion and metastasis have been well documented, the molecular determinants governing MΦ phenotypes and functions during their interactions with tumor cells remain incompletely understood. In the present study, we demonstrate that SRA, an innate immune pattern recognition receptor, acts as a key regulator of MΦ-BCa cell crosstalk that promotes subsequent lung metastasis. Specifically, SRA is required not only for MΦ-mediated enhancement of BCa cell invasiveness but also for maintaining a tumor-promoting MΦ phenotype characterized by alternatively activated M2-like features. Extending our previous findings that SRA impairs T cell-mediated adaptive antitumor immunity (14,15), the present study provides the first evidence that tumor-educated, SRA-expressing MΦ suppress NK cell-mediated innate immune responses against BCa metastases. Collectively, our findings provide new molecular insights into the dynamic interactions between host immune cells and BCa cells during metastatic colonization and support the therapeutic potential of targeting SRA to control BCa metastasis.

Using both experimental and spontaneous metastasis models, we have established the functional significance of MΦ-associated SRA as a novel host factor regulating BCa metastasis. SRA loss, particularly in MΦ, significantly impairs lung metastasis of mammary tumors in syngeneic mice. Furthermore, MΦ depletion diminishes the differences in metastatic burden between WT and SRA-deficient mice, providing additional evidence that the pro-metastatic effects of SRA are primarily mediated through MΦ. These findings are consistent with the well-recognized roles of MΦ in promoting tumor progression and metastasis. A particularly striking finding of our study is that SRA deficiency reprograms the metastatic lung microenvironment, as evidenced by reduced expression of EMT-associated signature genes. EMT is an important process through which cancer cells acquire migratory and invasive properties that facilitate their dissemination and colonization of distant organs (36–38). Given the well-established role of tumor-associated macrophages in inducing EMT (39), our findings suggest that SRA-expressing MΦ are important for maintaining EMT-associated features of disseminated BCa cells within the lung metastatic microenvironment.

We further demonstrate the SRA-dependent effects of MΦ on BCa cell invasiveness using a transwell co-culture model. SRA absence in MΦ significantly attenuates their ability to promote the migration and invasion of mouse mammary tumor cells, an effect that is further supported by pharmacological inhibition and antibody-mediated blockade of SRA. Consistent with the RNA-seq findings demonstrating reduced EMT-associated signatures in the metastatic lung microenvironment of SRA-deficient mice, we further show that SRA loss diminishes the ability of MΦ to induce the expression of EMT-associated molecules, including cadherins and vimentin, in BCa cells. Importantly, mammary tumor cells recovered from co-culture with SRA-deficient MΦ exhibit reduced metastatic potential compared with those conditioned by their SRA-expressing counterparts, further supporting a critical role for MΦ-associated SRA in promoting the invasive and metastatic properties of BCa cells.

Using a cytokine/chemokine multiplex array, we sought to investigate MΦ-derived pro-invasive signals regulated by SRA. Although the involvement of other immune-related mediators cannot be completely excluded, our findings identify CXCL1 as a major SRA-dependent chemokine produced by MΦ. Neutralization of CXCL1 in the co-culture system abrogates the enhanced tumor cell invasion mediated by SRA-expressing MΦ. Our in vivo findings further support this mechanism, demonstrating reduced CXCL1 expression in the metastatic lung microenvironment of SRA-deficient mice. These results suggest that SRA promotes BCa metastasis, at least in part, through MΦ-derived CXCL1. Consistent with our findings, previous studies have shown that MΦ-derived CXCL1 promotes BCa metastasis (28) and contributes to pre-metastatic niche formation (40). Although our findings establish the functional importance of the SRA-CXCL1 axis in supporting BCa cell invasiveness, further studies are needed to identify the tumor-derived signals that engage SRA-dependent signaling in MΦ and trigger CXCL1 production.

Tumor–immune interactions often involve reciprocal regulation through positive feedback loops that reinforce tumor-promoting responses. MΦ conditioned by cancer cells, commonly referred to as TAMs, typically acquire anti-inflammatory, pro-angiogenic, tissue-reparative, and immunosuppressive phenotypes characterized by various M2-like features. Another important finding of the present study is that SRA plays a critical role in directing MΦ polarization within the tumor microenvironment. Immunophenotypic analyses reveal that SRA loss increases the proportion of iNOS-positive M1-like MΦ while decreasing Arg1 or CD206-positive M2-like MΦ in metastatic lung tissues or during co-culture with BCa cells. Consistent with these findings, lung RNA-seq analysis demonstrates that SRA deficiency is associated with an enhanced M1-like MΦ gene signature, including *Lbp* and *Cd40*, accompanied by reduced expression of M2-like MΦ-associated genes, including *Mrc1*, *Maf*, and *Arg1*, compared with WT controls. Furthermore, SRA-dependent MΦ polarization is associated with broader reprogramming of the immune landscape in the metastatic lung microenvironment. Specifically, SRA loss reduces the expression of immunosuppressive genes, including *Arg1*, *Il10*, and *Mmp9*, while increasing the expression of immunostimulatory genes, including *Il12a*, *Il12b*, and *Il15*. Collectively, these findings suggest that SRA promotes a tumor-supportive MΦ phenotype while shaping an immunosuppressive metastatic lung microenvironment.

Although our previous studies demonstrated that SRA expressed by antigen-presenting cells, such as dendritic cells, suppresses T cell-mediated antitumor immunity (14,15), we did not observe significant differences in T-cell responses between WT and SRA-deficient mice despite their markedly different lung metastatic burdens. In contrast, SRA deficiency resulted in increased NK cell infiltration into the lungs, accompanied by an enhanced activation state. These changes were associated with increased expression of *Il15* and *Il18*, cytokines known to play important roles in NK cell maturation and activation (41). Consistent with these findings, RNA-seq analysis of metastatic lung tissues revealed significant alterations in NK cell-associated gene signatures following SRA deletion. NK cells, as major effectors of innate immunity, have been implicated in controlling BCa metastasis (42,43). Indeed, our functional studies demonstrate that NK cells isolated from tumor-bearing SRA-deficient mice exhibit significantly enhanced cytolytic activity compared with those from WT counterparts. We further provided the direct evidence showing that SRA loss in lung MΦ enhances their capacity to promote NK cell activation. Importantly, NK cell depletion in SRA-deficient mice increased BCa lung metastasis, suggesting that NK cells are critical mediators of the protective effects associated with SRA deficiency. Collectively, these findings identify MΦ-mediated NK cell inhibition as an important mechanism through which SRA regulates innate antitumor immunity at metastatic sites.

Although the metastatic cascade involves multiple stages, metastatic colonization following extravasation is considered a critical determinant of metastatic outcome, as disseminated cancer cells encounter a challenging microenvironment that differs substantially from that of the primary tumor (44), as well as immune surveillance within the host tissue (45). Given the marked changes in EMT-associated and immune signatures in the metastatic lung microenvironment following SRA deletion, our findings suggest that SRA acts as an important regulator of the metastatic niche, potentially by coordinating MΦ–tumor cell interactions and impairing NK cell-mediated immune surveillance to facilitate tumor colonization in the lungs. Our findings are consistent with recent studies demonstrating the involvement of lung-resident macrophages in BCa metastasis, particularly in the formation of the premetastatic niche (46,47). Given the ability of SRA to regulate reciprocal interactions between MΦ and tumor cells, it is also conceivable that SRA contributes to BCa development and progression at the primary tumor site. Supporting this possibility, our findings in the MMTV-PyMT spontaneous mammary tumor model demonstrate that SRA deficiency suppresses primary mammary tumor progression as well as subsequent lung metastasis.

The identification of SRA as a critical host determinant of BCa metastasis may provide a basis for developing novel therapeutic strategies to target metastatic progression. Indeed, SRA-targeting agents developed in our studies, including the small-molecule inhibitor Rhein (34,35) and the SRA-blocking antibody 3D11, significantly suppress BCa cell invasiveness and reduce lung metastatic burden. Beyond the experimental lung metastasis model, we further demonstrate that Rhein treatment effectively suppresses spontaneous lung metastasis in the MMTV-PyMT transgenic model, providing additional evidence for the therapeutic potential of targeting SRA to prevent establishment of BCa lung metastases. Given the immunosuppressive effects of SRA on both innate and adaptive antitumor immunity, as demonstrated in the present study and our previous work, biological or pharmacological inhibition of SRA may also offer opportunities for combination strategies with other cancer-directed therapies to reduce metastatic progression and improve treatment outcomes in BCa patients.

## Supporting information

BCa metastasis sup figures

Supplementary figure S4E-SRA

## Acknowledgments

This work was supported by DoD Breast Cancer Research Program W81XWH2110056, NIH NCI R01 CA280194, and the VCU Massey Comprehensive Cancer Center Research Development Funds. Services in support of the research project were provided by the VCU Massey Comprehensive Cancer Center Flow Cytometry Core, Cancer Mouse Models Shared Resource, and Microscopy Shared resources, supported, in part, with funding from NIH-NCI Cancer Center Support Grant P30 CA016059.

## Authors’ contributions

Z.L., J.C., C.G., H.B., W.W., A.N., H.W. designed and performed the experiments and analyzed data. D.Z., generated anti-SRA monoclonal antibodies. P.H., assisted with study of macrophage interaction with cancer cells. M.D. provided bioinformatics support and analyzed RNAseq data. Y.Z. helped with the Rhein study; C.L., helped with antibody purification. H.D.B., helped with tumor resection study. X.F., S.S., and P.B.F. provided advice, helped with data analysis, and edited the manuscript. X-Y.W. and Z.L. supervised the overall study, designed experiments, analyzed data, and wrote the manuscript.

## Data availability

All data needed to evaluate the conclusions are present in the paper and/or the Supplementary Materials.

## Additional Information

Supplementary Materials accompanies this paper.

