## Supplementary material for "Scavenger Receptor A Functions as a Major Driver of Breast Cancer Metastasis by Orchestrating Macrophage−Tumor Cell Interplay and Remodeling the Lung Metastatic Niche": BCa metastasis sup figures

### Slide 1
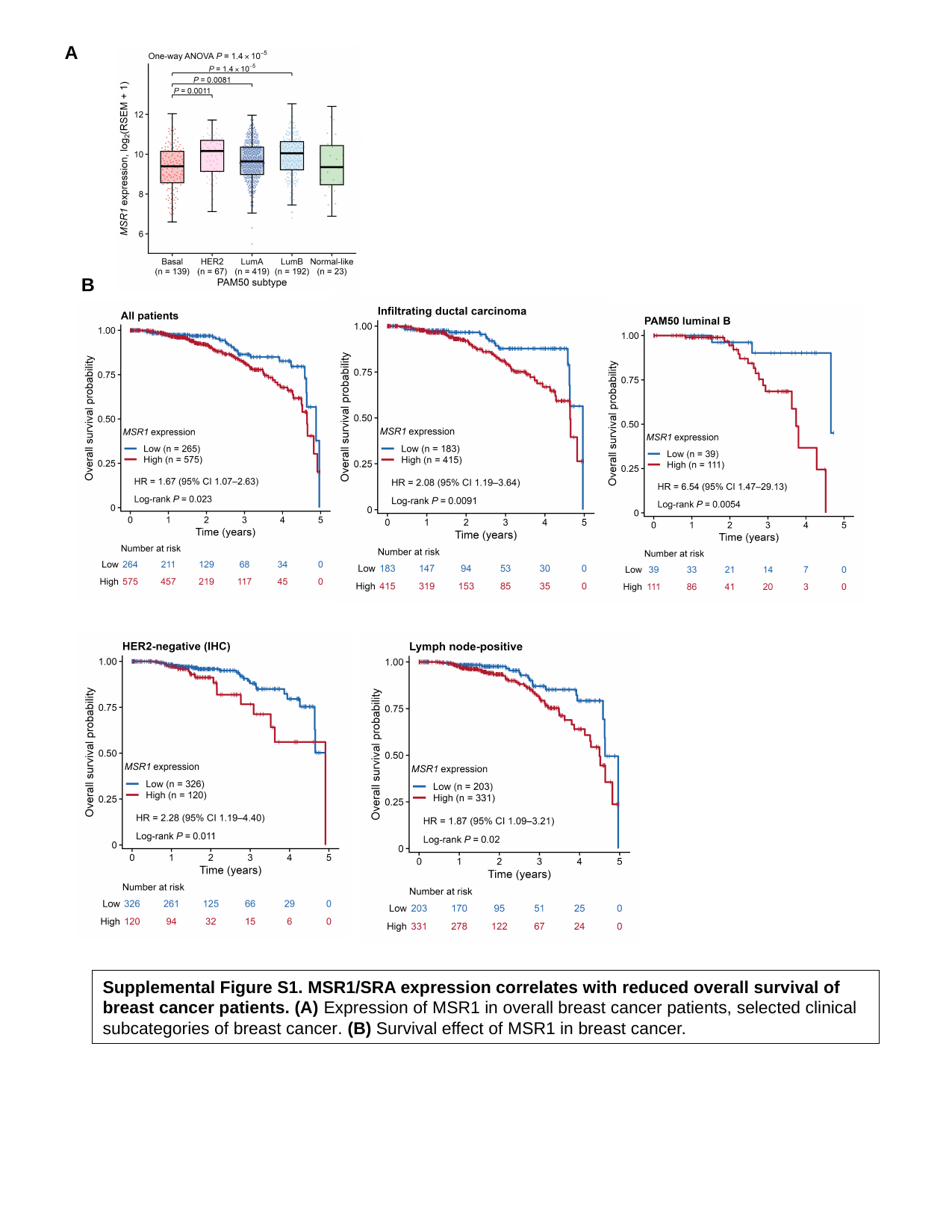

A
B
Supplemental Figure S1. MSR1/SRA expression correlates with reduced overall survival of breast cancer patients. (A) Expression of MSR1 in overall breast cancer patients, selected clinical subcategories of breast cancer. (B) Survival effect of MSR1 in breast cancer.

### Slide 2
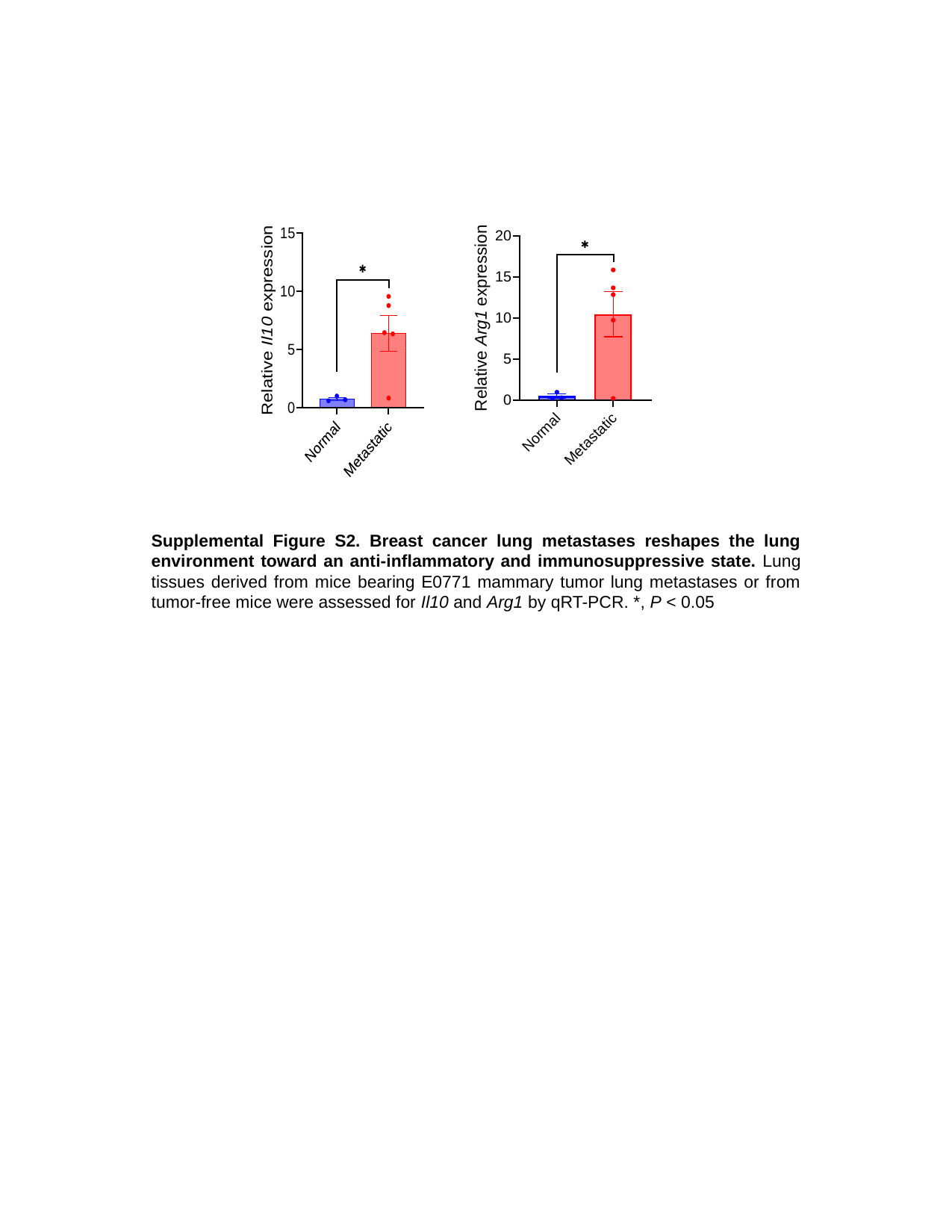

Supplemental Figure S2. Breast cancer lung metastases reshapes the lung environment toward an anti-inflammatory and immunosuppressive state. Lung tissues derived from mice bearing E0771 mammary tumor lung metastases or from tumor-free mice were assessed for Il10 and Arg1 by qRT-PCR. *, P < 0.05

### Slide 3
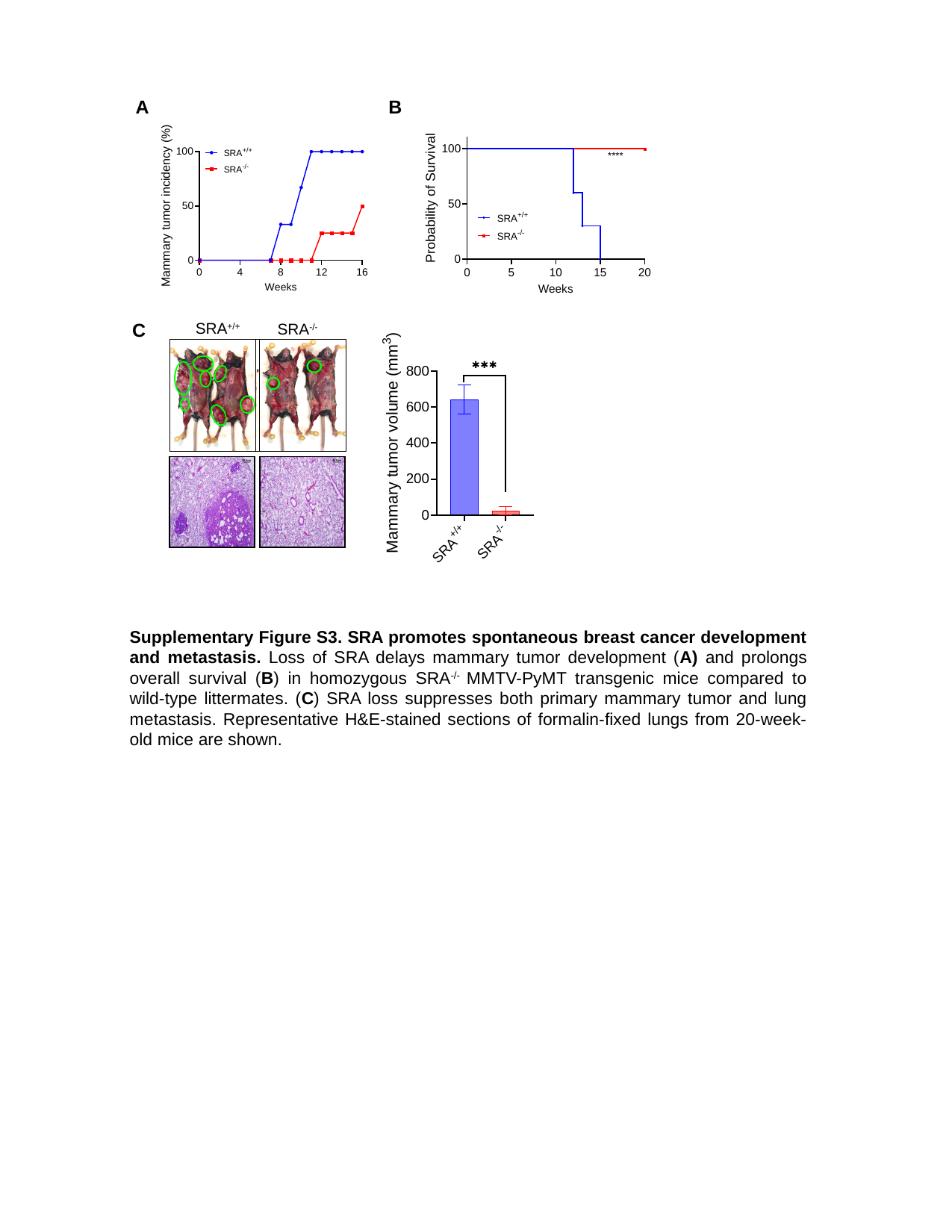

A
B
C
SRA^+/+^
SRA^-/-^
Supplementary Figure S3. SRA promotes spontaneous breast cancer development and metastasis. Loss of SRA delays mammary tumor development (A) and prolongs overall survival (B) in homozygous SRA^-/-^ MMTV-PyMT transgenic mice compared to wild-type littermates. (C) SRA loss suppresses both primary mammary tumor and lung metastasis. Representative H&E-stained sections of formalin-fixed lungs from 20-week-old mice are shown.

### Slide 4
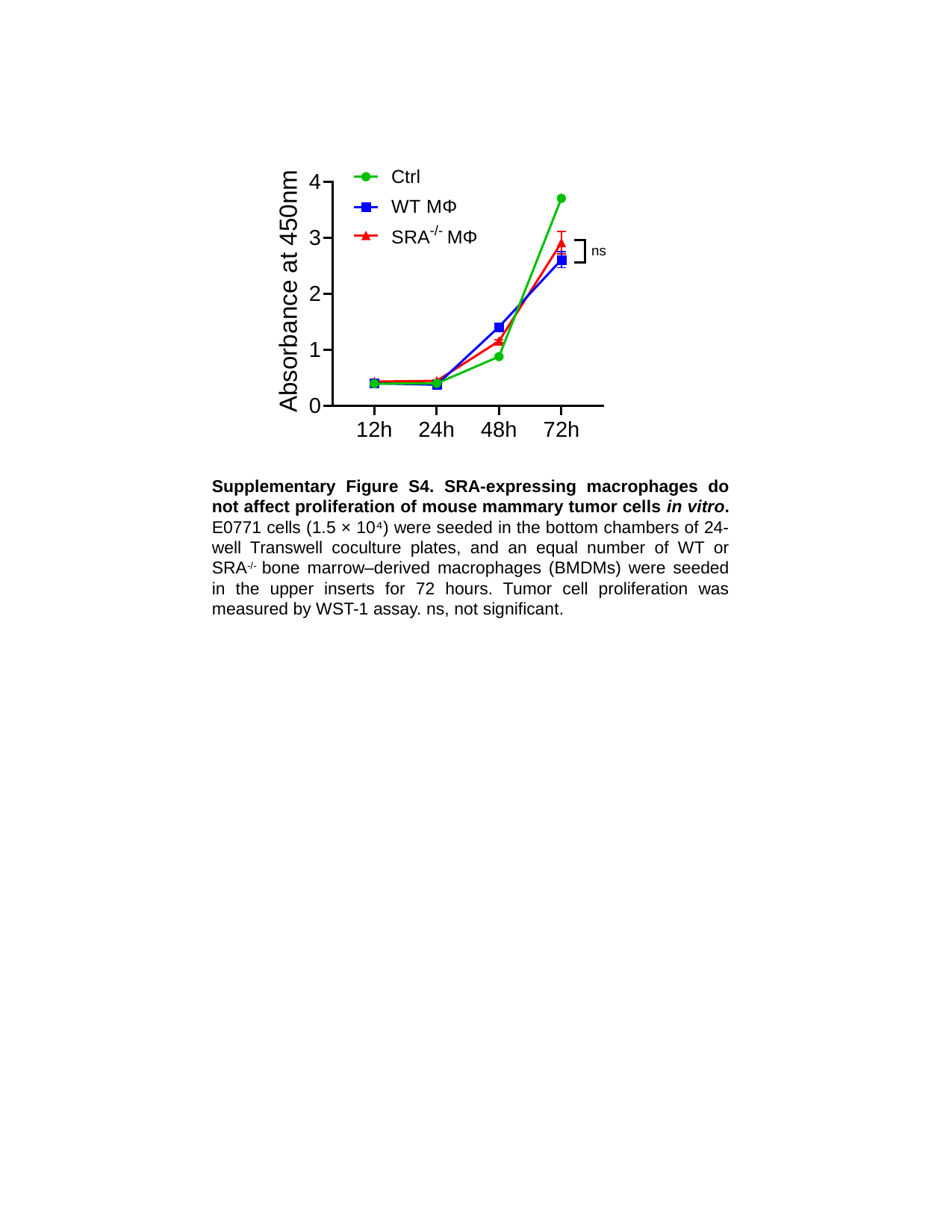

Supplementary Figure S4. SRA-expressing macrophages do not affect proliferation of mouse mammary tumor cells in vitro. E0771 cells (1.5 × 10⁴) were seeded in the bottom chambers of 24-well Transwell coculture plates, and an equal number of WT or SRA^-/-^ bone marrow–derived macrophages (BMDMs) were seeded in the upper inserts for 72 hours. Tumor cell proliferation was measured by WST-1 assay. ns, not significant.

### Slide 5
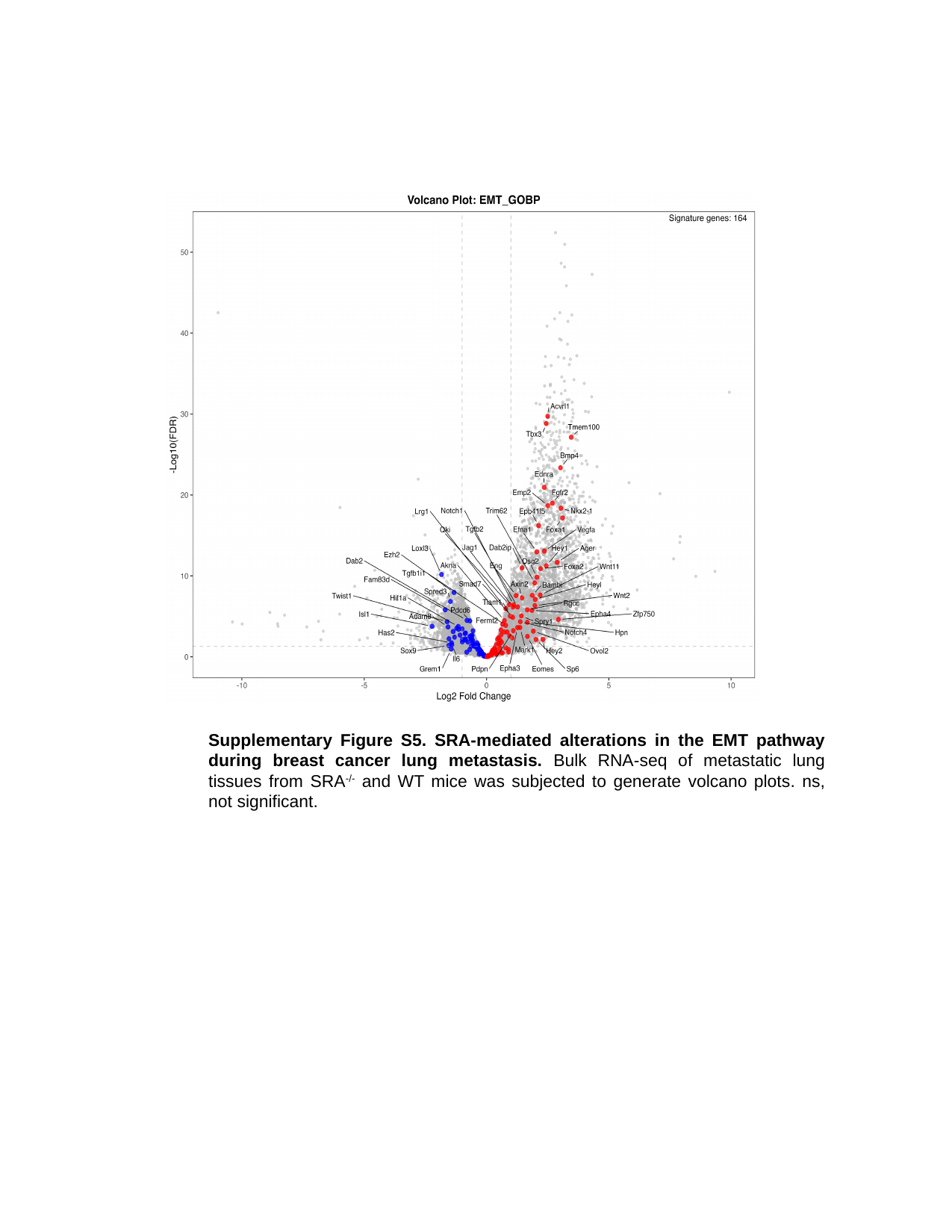

Supplementary Figure S5. SRA-mediated alterations in the EMT pathway during breast cancer lung metastasis. Bulk RNA-seq of metastatic lung tissues from SRA^-/-^ and WT mice was subjected to generate volcano plots. ns, not significant.

### Slide 6
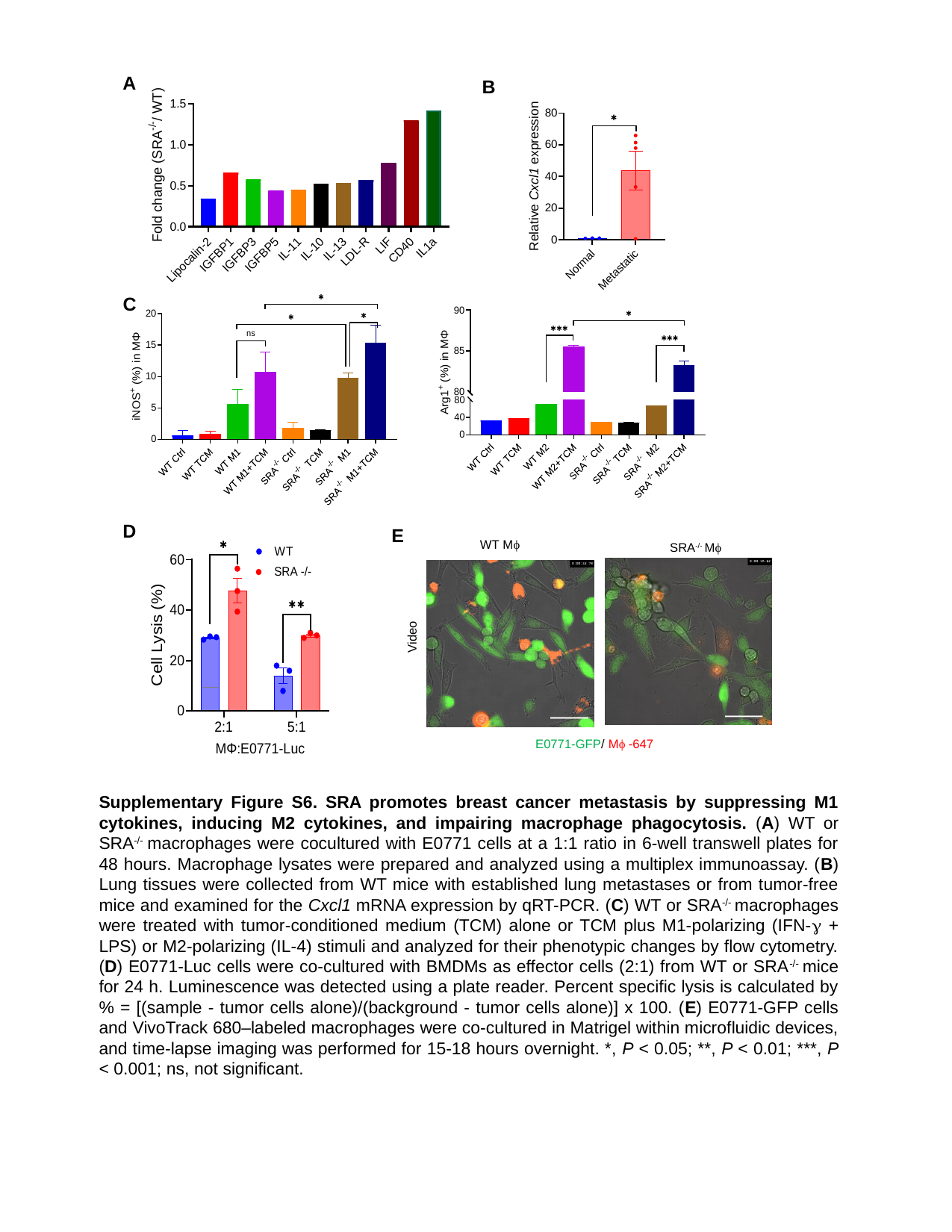

A
B
C
D
E
WT Mϕ
SRA^-/-^ Mϕ
E0771-GFP/ Mϕ -647
Video
Supplementary Figure S6. SRA promotes breast cancer metastasis by suppressing M1 cytokines, inducing M2 cytokines, and impairing macrophage phagocytosis. (A) WT or SRA^-/-^ macrophages were cocultured with E0771 cells at a 1:1 ratio in 6-well transwell plates for 48 hours. Macrophage lysates were prepared and analyzed using a multiplex immunoassay. (B) Lung tissues were collected from WT mice with established lung metastases or from tumor-free mice and examined for the Cxcl1 mRNA expression by qRT-PCR. (C) WT or SRA^-/-^ macrophages were treated with tumor-conditioned medium (TCM) alone or TCM plus M1-polarizing (IFN-γ + LPS) or M2-polarizing (IL-4) stimuli and analyzed for their phenotypic changes by flow cytometry. (D) E0771-Luc cells were co-cultured with BMDMs as effector cells (2:1) from WT or SRA^-/-^ mice for 24 h. Luminescence was detected using a plate reader. Percent specific lysis is calculated by % = [(sample - tumor cells alone)/(background - tumor cells alone)] x 100. (E) E0771-GFP cells and VivoTrack 680–labeled macrophages were co-cultured in Matrigel within microfluidic devices, and time-lapse imaging was performed for 15-18 hours overnight. *, P < 0.05; **, P < 0.01; ***, P < 0.001; ns, not significant.

### Slide 7
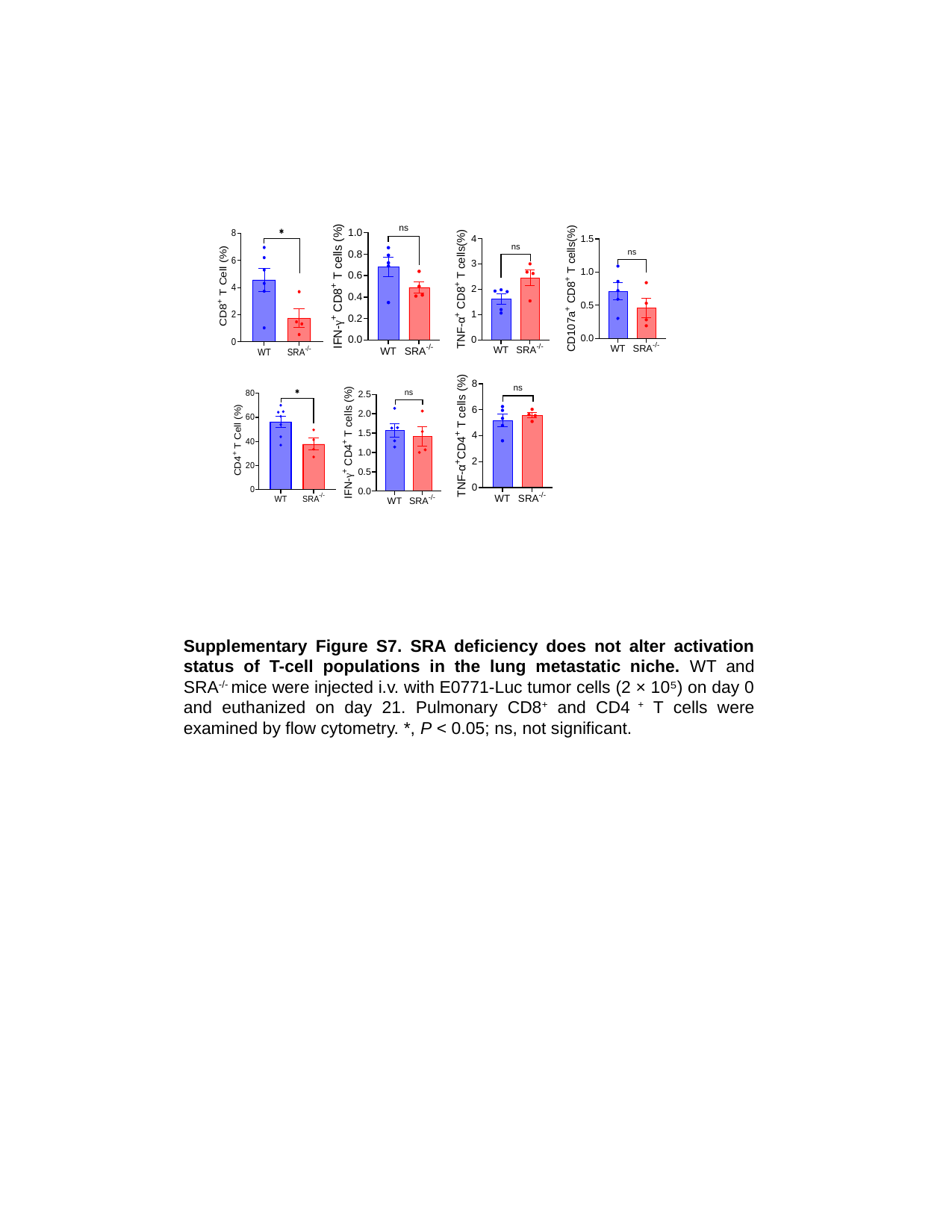

Supplementary Figure S7. SRA deficiency does not alter activation status of T-cell populations in the lung metastatic niche. WT and SRA^-/-^ mice were injected i.v. with E0771-Luc tumor cells (2 × 10⁵) on day 0 and euthanized on day 21. Pulmonary CD8^+^ and CD4 ^+^ T cells were examined by flow cytometry. *, P < 0.05; ns, not significant.

### Slide 8
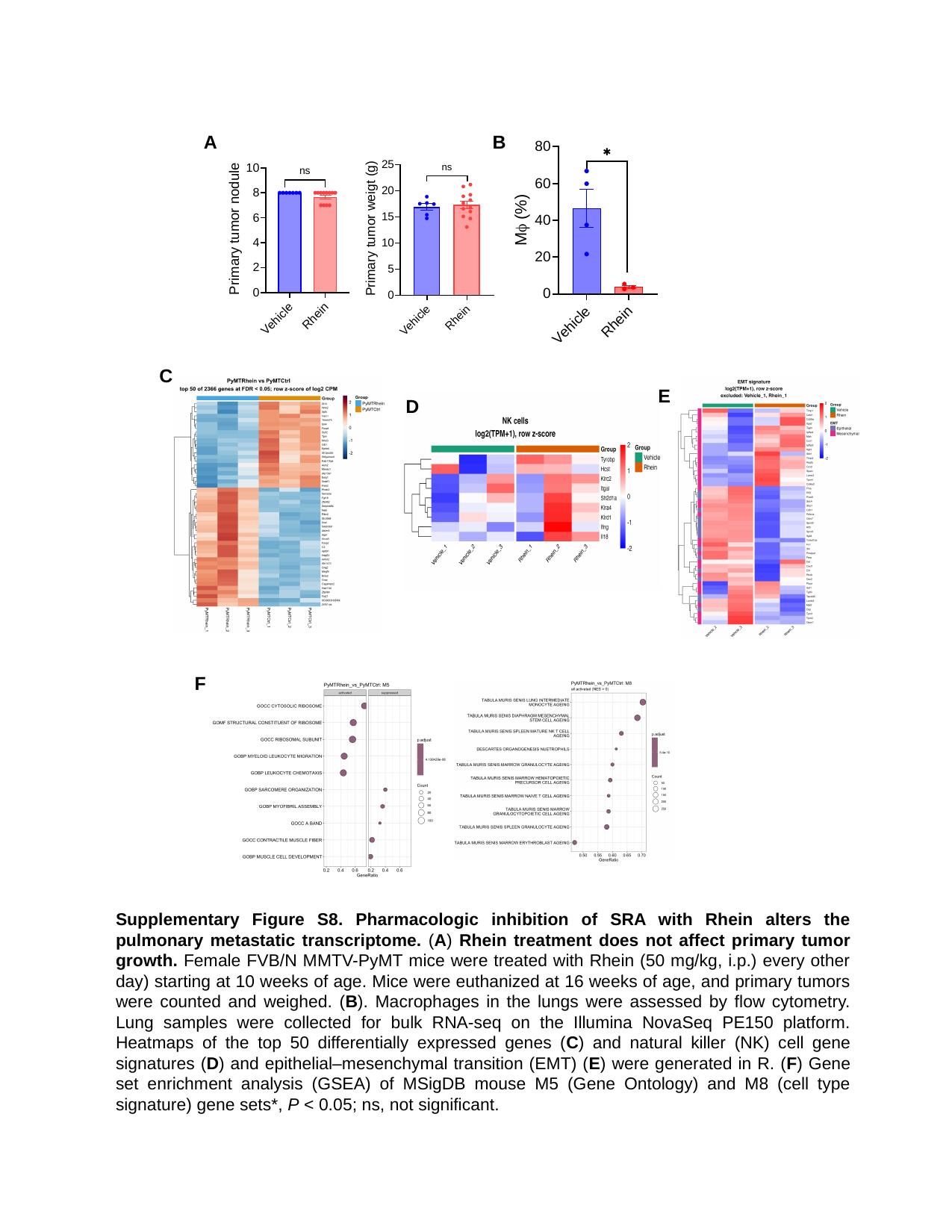

A
B
C
E
D
F
Supplementary Figure S8. Pharmacologic inhibition of SRA with Rhein alters the pulmonary metastatic transcriptome. (A) Rhein treatment does not affect primary tumor growth. Female FVB/N MMTV-PyMT mice were treated with Rhein (50 mg/kg, i.p.) every other day) starting at 10 weeks of age. Mice were euthanized at 16 weeks of age, and primary tumors were counted and weighed. (B). Macrophages in the lungs were assessed by flow cytometry. Lung samples were collected for bulk RNA-seq on the Illumina NovaSeq PE150 platform. Heatmaps of the top 50 differentially expressed genes (C) and natural killer (NK) cell gene signatures (D) and epithelial–mesenchymal transition (EMT) (E) were generated in R. (F) Gene set enrichment analysis (GSEA) of MSigDB mouse M5 (Gene Ontology) and M8 (cell type signature) gene sets*, P < 0.05; ns, not significant.
